# Variations in the Inhibition of Human, Mushroom, and Bacterial Isozymes of Tyrosinase

**DOI:** 10.64898/2026.12.05.771629

**Authors:** Wanli Jin, Ye Yuan, Zyta M. Ziora, Mark A.T. Blaskovich

**Affiliations:** Centre for Chemistry and Drug Discovery, Institute for Molecular Bioscience, The University of Queensland, St. Lucia, QLD, 4072, Australia

**Author notes:** Correspondence (Mark A.T. Blaskovich).

## Abstract

Tyrosinase is a copper-containing enzyme found in animals, plants and microorganisms which controls the synthesis of melanin, via hydroxylation of monophenols to *o*-diphenols and oxidation of *o*-diphenols to their corresponding *o*-quinones. Human tyrosinase is a key biological target to treat hyperpigmentation, with inhibitors also attracting attention for potential as therapeutics for melanoma and Parkinson’s disease. However, screening for new tyrosinase inhibitors widely uses mushroom tyrosinase (mTYR) as a substitute for the human isoform due to the limited accessibility of hTYR and widespread commercial availability of mTYR. The approach is based on the rationale that the highly conserved nature of the copper-containing active pocket would provide consistent structure-activity relationships across tyrosinase isoforms, regardless of the intended therapeutic target. However, a number of inhibitors developed through this strategy have shown poor activity when tested against human tyrosinase (hTYR), raising concerns about the applicability of mTYR as a reliable model to develop hTYR inhibitors. In this work, we successfully expressed both hTYR and a bacterial tyrosinase (bTYR), then compared the inhibitory activity of a set of reported tyrosinase inhibitors, as well as a set of resorcinol derivatives, against mTYR, hTYR and bTYR. The results show large variations in activity patterns across the different tyrosinases, demonstrating that the use of mTYR as a model for the routine screening of inhibitors (as seen in almost all published literature) is not a promising avenue for obtaining genuine human tyrosinase inhibitors.

## 1. Introduction

Tyrosinase is a monooxygenase enzyme found in multiple organisms, humans, animals, insects, plants, fungi, and bacteria.^1^ It plays a key role in the synthesis of the melanin pigments, including eumelanin (brown to black), pheomelanin (yellow to red), and neuromelanin (found in the brain). Despite structural differences of the enzyme in various types of organisms, the structure and function of the core active site are preserved.^2^ The process of melanin biosynthesis starts with tyrosinase oxidation of the substrate, the amino acid tyrosine, in a two-step process through L-DOPA and dopaquinone.^3^ In plants, increased tyrosinase activity is involved in the browning of fruits and vegetables,^4^ with tyrosinase inhibitors potentially useful to increase food longevity. In humans, the skin pigment eumelanin is capable of absorbing UV and visible light, so plays significant role in protecting human skin from sun exposure. Melanin also protects cells by scavenging reactive oxygen species (ROS).^5^ Dysregulated production of melanin is influenced by various genetic and environmental factors. In normal skin melanocyte tyrosinase activity is mainly regulated mainly by post-translational control, with melanocytes from people with pale skin containing the same amount of tyrosinase RNA and number of tyrosinase molecules as melanocytes from people with dark skin, but exhibiting about ten-fold less tyrosinase activity and melanin content.^6^ The overproduction of melanin, known as hyperpigmentation, leads to dermatological conditions such as freckles, melasma, senile lentigo, and melanoma.^7^ Conversely, a loss of skin pigments leads to depigmentation skin disorders, such vitiligo, an autoimmune disease causing pale patches on the skin.^8^ The only current clinical use of tyrosinase inhibitors is primarily cosmetic, with weak inhibitors kojic acid, arbutin, and hydroquinone used as skin whitening or depigmentation agents.^9–11^ However, tyrosinase is overexpressed in more than 75% of all melanoma tumour cells.^12–13^ Tyrosinase inhibitors are therefore being pursued as sensitisers of melanoma cells, potentially boosting the activity of melanoma therapeutics.^14–15^ Furthermore, dysregulation of neuromelanin in brain neurons has been associated with Parkinson’s disease, as recently reviewed,^15^ presenting another potential therapeutic indication for tyrosinase inhibitors.

The tyrosinase family shares a conserved active site, a di-copper centre coordinated by six histidines, but there are many differences between isoforms. This is problematic from a drug discovery perspective, as almost all reported inhibitors are discovered using commercially available and inexpensive mushroom tyrosinase (mTYR). Indeed, the majority of publications never even test for activity against hTYR as, until recently, it was not available commercially, and is difficult to express, with poor yields and /or purity, and/or correct three-dimension folding. Current commercial versions of hTYR are much more expensive than mTYR (hTYR 50 µg for $US319, vs mTYR approx. 25 mg for $US147^16^). Whilst mTYR is a soluble oligomeric protein in the cytosol, hTYR is a highly glycosylated transmembrane monomeric enzyme anchored in the melanosome membrane.^1^ mTYR has low homology to the hTYR, with 21% overall identity. bTYR has 32% overall identity to hTYR and 24% to mTYR (**Figures 1 and 2**). Some hot spot amino acid residues located near the hTYR active site directly interact with inhibitors, so variation in activity would be expected. Some inhibitors, including kojic acid, arbutin, and hydroquinone, have already been demonstrated to show high inhibition against mTYR but low inhibition against hTYR.^1^

**Figure 1.**
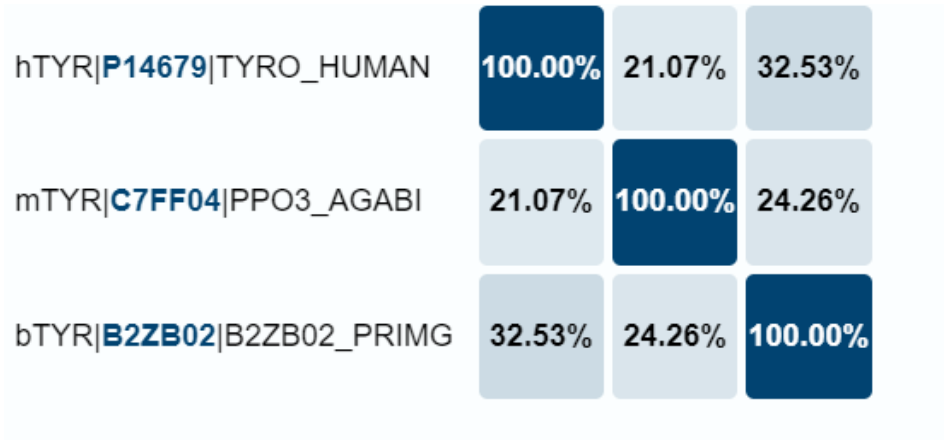
Percent Identity Matrix of between hTYR (*Homo sapiens*), mTYR (*Agaricus bisporus* isoform PPO3), and bTYR (*Bacillus megaterium*).

**Figure 2.**
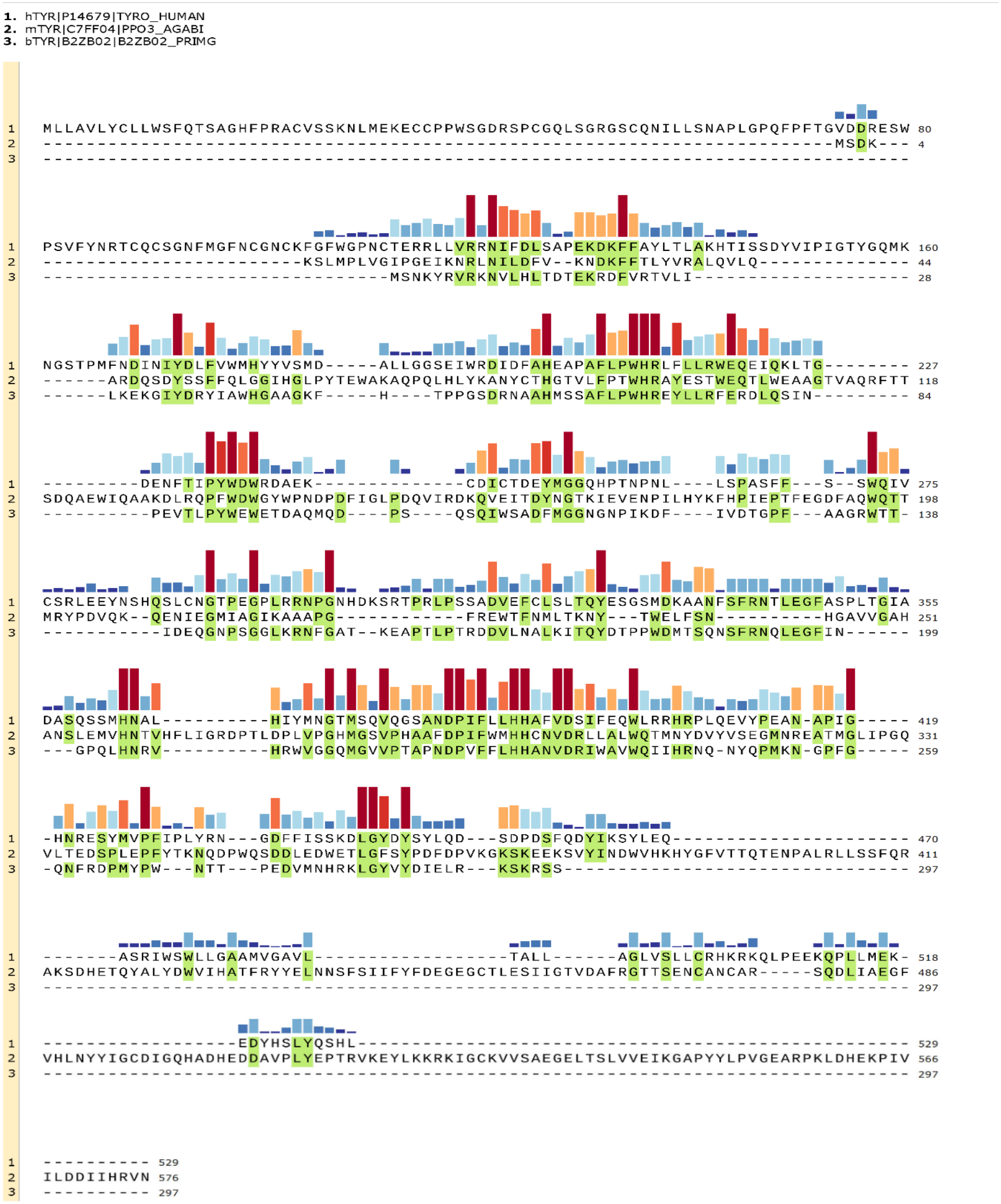
Multiple sequence alignment between hTYR (*Homo sapiens*), mTYR (*Agaricus bisporus* isoform PPO3), and bTYR (*Bacillus megaterium*). Sequence conservation is shown as coloured bars. Consensus sequences are highlighted in green.

Therefore, the common practice of using commercially available mTYR to screen for genuine human tyrosinase inhibitors is likely to produce erroneous results: In order to enable a medicinal chemistry campaign to develop hTYR inhibitors as therapeutics, it is critical to produce human tyrosinase for routine inhibitor screening. Furthermore, while co-crystal structures of inhibitors bound to mTYR (e.g. see PDB 2Y9X^17^) or bTYR (e.g. see PDB 5I38, 5I3A, 5I3B,^18^ 6EI4^19^) are available, a structure of hTYR has not yet been produced, which would be invaluable for inhibitor design. While the arrival of AlphaFold protein structure prediction has generally reduced the reliance on obtaining crystal structures, TYR presents a unique case, as AlphaFold to date has difficulty with metal ion active sites.

Human tyrosinase is a highly glycosylated transmembrane protein that is difficult to produce. It has four conserved regions: an N-terminal signal peptide, a large intra-melanosomal domain, a single transmembrane α-helix, and a small flexible C-terminal cytoplasmic domain.^17^ Several groups have produced the protein in various expression systems (**Table 1**) but obtaining highly pure and active hTYR in sufficient amounts is still a major challenge.^20–25^ hTYR is heterogeneously glycosylated with either six or all seven glycosylation sites occupied; glycosylation is necessary for protein folding or maturation and is crucial for enzyme activity.^22^ Dijkstra and co-workers expressed full-length and truncated human tyrosinase and crystallized TYR variants in both glycosylated and deglycosylated forms; the preliminary X-ray diffraction patterns of selected crystals resulted in limited resolution.^23^

**Table 1.**
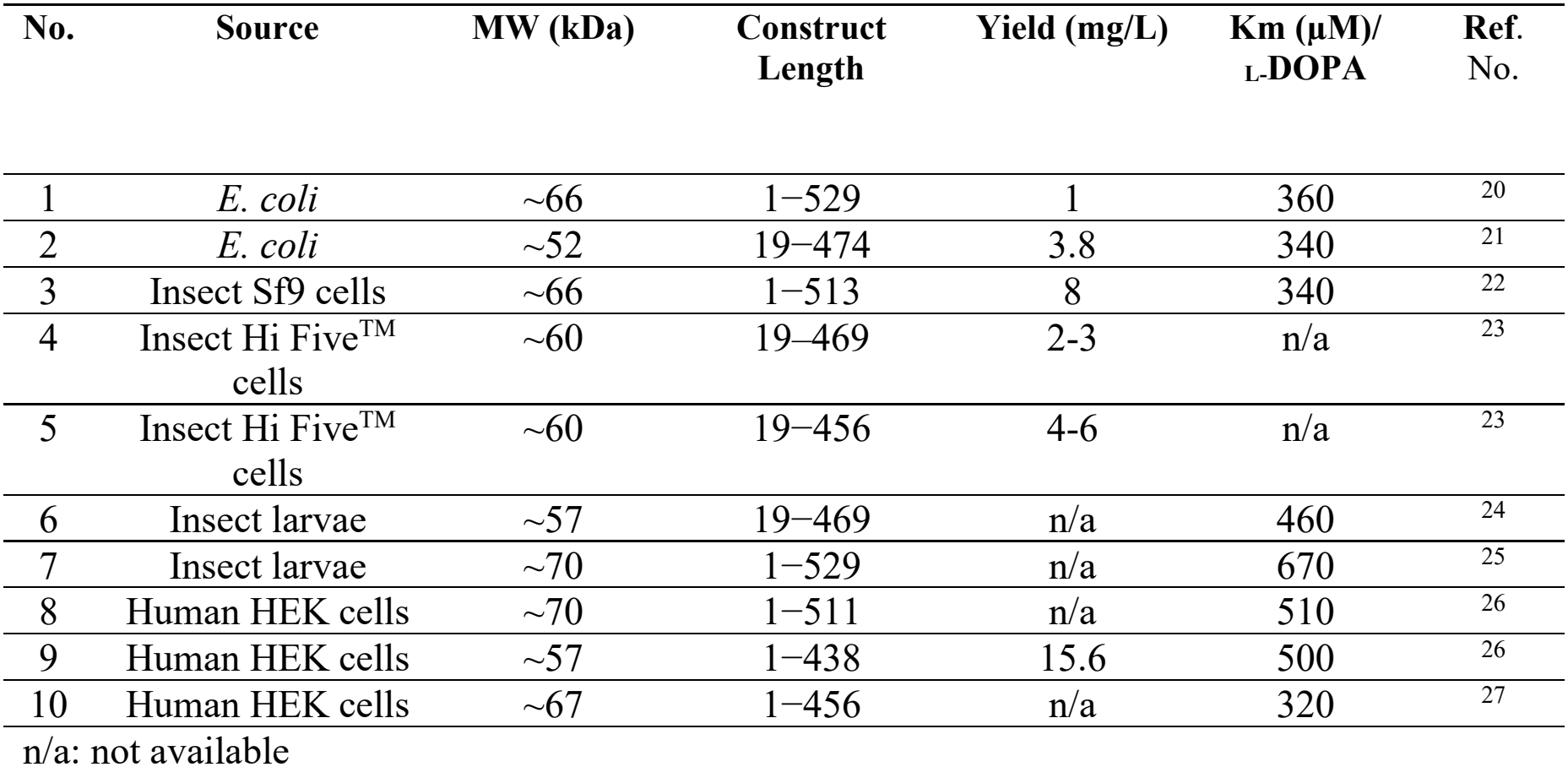
Comparison of recombinant expression systems for hTYR.

| **No.** | **Source** | **MW (kDa)** | **Construct Length** | **Yield (mg/L)** | **Km (µM)/ <sub>L-</sub>DOPA** | **Ref**. No. |
|---|---|---|---|---|---|---|
| 1 | *E. coli* | ~66 | 1−529 | 1 | 360 | <sup>20</sup> |
| 2 | *E. coli* | ~52 | 19−474 | 3.8 | 340 | <sup>21</sup> |
| 3 | Insect Sf9 cells | ~66 | 1−513 | 8 | 340 | <sup>22</sup> |
| 4 | Insect Hi Five<sup>TM</sup> cells | ~60 | 19–469 | 2-3 | n/a | <sup>23</sup> |
| 5 | Insect Hi Five<sup>TM</sup> cells | ~60 | 19−456 | 4-6 | n/a | <sup>23</sup> |
| 6 | Insect larvae | ~57 | 19−469 | n/a | 460 | <sup>24</sup> |
| 7 | Insect larvae | ~70 | 1−529 | n/a | 670 | <sup>25</sup> |
| 8 | Human HEK cells | ~70 | 1−511 | n/a | 510 | <sup>26</sup> |
| 9 | Human HEK cells | ~57 | 1−438 | 15.6 | 500 | <sup>26</sup> |
| 10 | Human HEK cells | ~67 | 1−456 | n/a | 320 | <sup>27</sup> |

n/a: not available

In the study, we express and purify recombinant bTYR and hTYR constructs, assess their enzymatic activity along with a commercially available mTYR, then compare the inhibitory activity of a set of commercially available inhibitors as well as some resorcinol compounds selected due to their similarity to the natural DOPA substrate.

## 2. Materials and Methods

Reagents and solvents were used as received from the supplier. Dimethyl sulfoxide (DMSO) (Cat# 5879), methanol (Cat# 322415), substrate L-DOPA (Cat# D9628), positive controls kojic acid (Cat# K3125) and arbutin (Cat# Y0000806) and test compounds were sourced from Sigma-Aldrich. 4-Butylresorcinol was purchased from Vivimed Labs (Hyderabad, India). Racemic rhododendrol was from Cheminstock (Shanghai, China). All other resorcinol derivatives were synthesized for these experiments by Witega Laboratorien (Berlin, Germany) Mushroom tyrosinase (Cat# T3824) was purchased from Sigma-Aldrich, USA, with a specific activity of 7164 U/mg.; Assay buffer components NaH_2_PO_4_.2H_2_O (Cat# A11316) and Na_2_HPO_4_ (Cat# S3264) were purchased from Alfa Aesar and Sigma-Aldrich, respectively, with assay indicator MBTH (Cat# 65875) from Sigma-Aldrich. Eppendorf Protein LoBind 1.5 mL tubes (Cat# 0030108116) were purchased from Eppendorf South Pacific Pty Ltd, Australia. Corning® 96 Well Clear Polystyrene Microplates (Cat# CLS3370) were purchased from Sigma-Aldrich, USA.. Materials for the human tyrosinase expression and purification were supplied and consumed at the Protein Expression Facility (PEF) at UQ. Materials for the bacterial tyrosinase expression and purification were supplied and consumed at the Australian Institute for Bioengineering and Nanotechnology, UQ.

### 2.1 Human and bacterial tyrosinase expression and purification

#### Generation of recombinant baculovirus

The hTYR sequence (residues 19-456) including an intramelanosomal domain with a binuclear copper binding site was ordered from Genscript and amplified for cloning into pBAC_gp67_10xHis vector (gp67 as a signal peptide) and expressed in the flashBAC™ baculovirus expression system initially. For optimisation, the construct was amplified for cloning into pFastbac vector by using primers containing the honeybee melittin (HBM) signal sequence and a Tobacco Etch Virus (TEV) cleavage site. The sequence of hTYR (19-456) used was:

HFPRACVSSKNLMEKECCPPWSGDRSPCGQLSGRGSCQNILLSNAPLGPQFPFTGVDDRESWPSVFYNRTCQCSGNFMGFNCGNCKFGFWGPNCTERRLLVRRNIFDLSAPEKDKFFAYLTLAKHTISSDYVIPIGTYGQMKNGSTPMFNDINIYDLFVWMHYYVSMDALLGGSEIWRDIDFAHEAPAFLPWHRLFLLRWEQEIQKLTGDENFTIPYWDWRDAEKCDICTDEYMGGQHPTNPNLLSPASFFSSWQIVCSRLEEYNSHQSLCNGTPEGPLRRNPGNHDKSRTPRLPSSADVEFCLSLTQYESGSMDKAANFSFRNTLEGFASPLTGIADASQSSMHNALHIYMNGTMSQVQGSANDPIFLLHHAFVDSIFEQWLRRHRPLQEVYPEANAPIGHNRESYMVPFIPLYRNGDFFISSKDLGYDYSYLQDSD

#### Insect Cell Counting and Passaging

Sf9 and High Five^TM^ cell lines were cultured to maintain their growth at log phase. Ageing cell culture that has been maintained for longer than 30 passages (P30) can change the cell morphology and the doubling time, therefore keeping the passage number below P30 helps avoid decrease in cell growth and viability which inevitably affects protein expression.

#### Insect Cell Transfection and virus amplification

hTYR expression was performed by using two different systems, flashBAC™ baculovirus expression system and Bac-to-Bac® baculovirus expression system (Invitrogen). Sf9 cells were cultured with ESF921 medium and transfected by recombinant bacmid to obtain passage 1 budded virus (P1BV). Sf9 cell culture was infected by P1BV at an estimated MOI of 5 to obtain P2BV. Only Sf9 cells were used for insect cell transfection because of high titre and high efficiency.

#### Optimisation of expression conditions

Protein expression optimization was conducted with Sf9 and High FiveTM cells infected with P2BV at an MOI of 5 and incubated at 27°C or 21°C. Two temperatures were tested because rate of reactions at lower temperature could be slower and protein expression would be more stable and to reduce degradation. Cell density, viability and diameter were monitored for signs of infection and time-course samples were collected at different hours post-infection (hpi) for protein expression analysis. Sf9 cell culture was infected by P2BV to obtain high titre P3BV.

#### Scale-up protein production

For scale-up production, 2L Sf9 cell culture was infected by high titre P3BV. The culture was harvested at the expected viability (70–80%) and centrifuged at 12,000 g for 30 min at 25°C. The supernatant and cell pellet were collected and analyzed on a 12% SDS-polyacrylamide gel electrophoresis (PAGE) under reduced and denatured conditions. The SDS-PAGE gel was transferred onto polyvinylidene difluoride (PVDF) membrane using iBlot® Western blotting system (Life Technologies) and probed with an Anti-His-HRP (C-term.) antibody at a dilution on 1:5,000 for 1 h. Chemiluminescent signals were developed using ECL chemiluminescent substrate reagent kit (Life Technologies) and visualized on a Chemi-Doc^TM^ XRS+ imaging system (Bio-Rad Laboratories, Inc., CA, USA). The molecular weight (MW) was calculated using ProtParam.

#### Purification for the his-tagged and secreted protein

0.2 mM Protease inhibitor phenylmethylsulfonyl fluoride (PMSF) was added to the supernatant from scale-up expression, then filtered through a 0.22 µM filter and loaded on a 5 mL HisTrap Excel column and washed with wash buffer. Column-bound proteins were eluted with 15-20 mL elution buffer. TEV protease was added to the eluate which was then transferred to a dialysis membrane with a MW cut off of 14 kDa. The protein eluate was removed from the dialysis membrane and loaded on the 1 mL HisTrap HP column. Flow though containing the cleaved protein was collected. Bound proteins were eluted from the column with 5-10 ml elution buffer and kept for analysis. Supernatant and purification fractions were loaded onto a 4-20% gradient SDS-PAGE gel, imaged and transferred to a PVDF membrane for western blotting. Human tyrosinase including the His tag (hTYR-His) was detected on the membranes using an anti-His-HRP antibody. High-performance liquid chromatography - size exclusion chromatography (HPLC-SEC) was conducted to compare the size of cleaved and purified human tyrosinase that was directly after second purification and was flash-frozen in liquid nitrogen and thawed thereafter. 25 µg of cleaved and purified human tyrosinase was run on a Tosoh TSKgelG3000SWxL SEC column and compared with a run of 25 µg human tyrosinase that was flash frozen in liquid N_2_ and thawed thereafter. The mobile phase buffer was PBS + 200 mM NaCl. Retention times were compared to a MW standard run in the same buffer.

Further details of hTYR expression optimisation and purification are provided in the Supplementary Material.

### 2.2 Bacterial tyrosinase expression and purification

pET9d_bmTYR construct (KanR) was transformed into electrocompetent *E. coli* BL21 (DE3) Star strain then grown in LB medium containing 50 µg/mL kanamycin at 28°C, 200 rpm. At the exponential phase of growth (OD_600_ = 1), (isopropyl ß-D-1-thiogalactopyranoside (IPTG) was added to the culture media at the final concentration of 0.5 mM. Cells were cultured overnight for 15-20 h at 30°C, 200 rpm and then harvested by centrifugation, 4000 x g, 15 min, 4°C. The cell pellet was resuspended in extraction buffer, including 80 mL PBS + 350 mM NaCl, 25 mM imidazole, 0.2 mM PMSF, 2 mM benzamidine and 25 U/mL Turbonuclease. Cells were homogenized and disrupted by sonication using a microtip, 20% Amp, 1 sec on/off for 5 min on ice. The mix was incubated at 4°C for 30-60 min rotating or mixing frequently. Cell debris was removed by centrifugation at 20,000 g for 40 min at 4°C. The supernatant was loaded on a freshly stripped and recharged 5 mL HisTrap HP column equilibrated with extraction buffer (without protease inhibitors and nuclease). Following loading, the column was washed with extraction buffer until the UV signal is back to baseline. The column-bound proteins were eluted with extraction buffer supplemented with 500 mM imidazole. The eluate was dialysed against 5 L of 50 mM sodium phosphate, pH 6.5, 150 mM NaCl, 0.01 mM CuSO_4_. Precipitates were removed by centrifugation, 10,000 g for 10 min, 4°C. The concentration of protein was measured by Bradford. The purity of the protein was analyzed by SDS-PAGE.

Further details of bTYR expression optimisation and purification are provided in the Supplementary Material.

### 2.3 Tyrosinase inhibitory assay using 3-methyl-2-benzothiazolinone hydrazone hydrochloride (MBTH)

Stock solutions of test compounds were prepared in 100% DMSO then diluted to desired concentration. 2.5 mM L-DOPA solution was prepared with phosphate-buffed saline (PBS) at 20 mM, pH 6.8. 4 mM MBTH solution was prepared with PBS (20 mM, pH 6.8). Tyrosinase solution (150 µg/mL for human tyrosinase, 150 U/mL for mushroom tyrosinase, and 1.8 mg/mL for bacterial tyrosinase) was prepared with PBS (20 mM, pH 6.8). In a Corning® flat-bottom transparent 96 well plate, 100 µL PBS, 10 µL compound solution, 50 µL L-DOPA solution, and 20 µL of MBTH solution were added into wells and the plate was incubated at 37 °C for 10 minutes prior to measuring absorbance at 505 nm in a Tecan Plate Reader (Infinite M1000Pro). 20 µL tyrosinase was added to each well and the plate was incubated at 37 °C for another 10 min before measuring absorbance at 505 nm. the inhibition% was calculated according to the following equation:

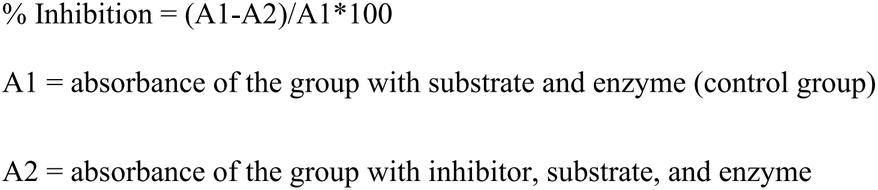

All samples were processed in triplicate. The values of % inhibition were imported into GraphPad Prism 8 for data analyses, including the determination of the half-maximal inhibitory concentration (IC_50_).

### 2.4 Kinetic study using 3-methyl-2-benzothiazolinone hydrazone hydrochloride (MBTH)

Samples preparations were same as for the tyrosinase inhibitory assay except L-DOPA was prepared in five concentrations: 2.0 mM, 1.5mM, 1.0 mM, 0.5 mM, and 0.25 mM. In a Corning® flat-bottom transparent 96 well plate, 100 µL PBS, 10 µL compound solution, 50 µL L-DOPA solution, and 20 µL of MBTH solution were added to a well and the plate was pre-incubated at 37 °C for 10 minutes. The absorbance of each vial was measured at 505 nm for 1 minute at 37 °C in 10-second intervals after adding 20 µL tyrosinase. This procedure was repeated in triplicate and all data were imported into GraphPad Prism 8 for data analyses.

### 2.5 Dopa oxidase assay

Stock solutions of test compounds and positive control (kojic acid) at 16 mM were prepared in 100% dimethyl sulfoxide (DMSO). 2-fold dilutions were conducted to obtain 8 mM, 4 mM, 2 mM, 1 mM, and 500 µM dilutions. 2.5 mM L-dopa solution was prepared with phosphate-buffed saline (PBS) at 20 mM, pH 6.8. The specific activity of mushroom tyrosinase purchased from Sigma-Aldrich was 7164 U/mg. 200 U/mL mushroom tyrosinase solution was prepared with PBS at 20mM, pH 6.8. In a Corning® flat-bottom transparent 96 well plate, 120 µL PBS, 10 µL compound solution, 50 µL L-dopa solution, and 20 µL of tyrosinase solution were added to a well in order in triplicates. This procedure was repeated for the treatment groups with high to low inhibitor concentrations and the control group with 100% DMSO in triplicates.

The plate was pre-incubated at 37 °C for 10 min in the Tecan Plate Reader (Infinite M1000Pro). Then the absorbance of the mixture in each well was measured at wavelength 492 nm. 20 µL mushroom tyrosinase was added to each well of the treatment groups and control group, and the plate was incubated at 37 °C for another 20 min. The absorbance of each well was measured during this period in a 1-min interval. The absorbance at 20 min incubation was used to calculate % Inhibition based on the equation below. The values of % inhibition were imported into GraphPad Prism 8 for data analyses, including the determination of the half-maximal inhibitory concentration (IC50).

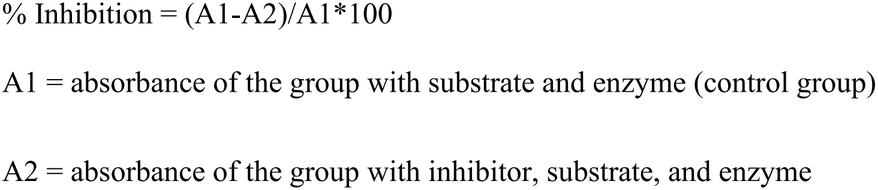

## 3. Results

### 3.1 Tyrosinase Expression

#### Human Tyrosinase

A truncated construct hTYR (19-456) was selected as it has a sequence length similar to a construct of human TYRP1 whose crystal structure has been identified.^23^ The gene construct, which includes an intramelanosomal domain with a binuclear copper binding site, was cloned into pBAC_gp67_10xHis vector (gp67 as a signal peptide) and expressed in the flashBAC™ baculovirus expression system. After a second purification step, protein with >99% purity was concentrated to 2 mg/mL using a VivaSpin concentrator with a MW cut-off of 10 kDa. The yield of the cleaved and purified hTYR was about 3 mg per litre of culture, comparable to reported works.^23^ Further details of hTYR expression, optimisation and purification are provided in the Supplementary Material.

#### Bacterial Tyrosinase

The bTYR from *Bacillus megaterium*, composed of 297 amino acids, was extracted, purified, and concentrated at 2.2 mg/mL. The purity of the purified bTYR was ∼80%, with a molecular mass around 39 kDa as determined by SDS-PAGE. The tyrosinase was determined to be a monomer with a relative molecular mass of 39 kDa according to gel filtration. Further details of bTYR expression, optimisation and purification are provided in the Supplementary Material.

### 3.2 Comparison of Tyrosinase Assays

#### Dopa oxidase assay for detecting product formation

The Dopa oxidase assay was first used for determining the inhibitory activity of the well-known tyrosinase inhibitor kojic acid and synthetic hydroxy-substituted benzoic/cinnamic acid derivatives. The Dopa oxidase assay relies on dopachrome formation, which is detected once the mushroom tyrosinase is added to the substrate L-dopa in PBS. The enzyme catalyses the oxidation of the L-DOPA to form L-dopaquinone, which then undergoes spontaneous cyclisation to form dopachrome, which has an absorbance of 492 nm and is therefore measured spectrophotometrically (**Figure 3**). The assay is still widely used as it is inexpensive and can be readily conducted in less-resourced countries, where much of the research on tyrosinase inhibitors has been conducted in the past.

**Figure 3.**
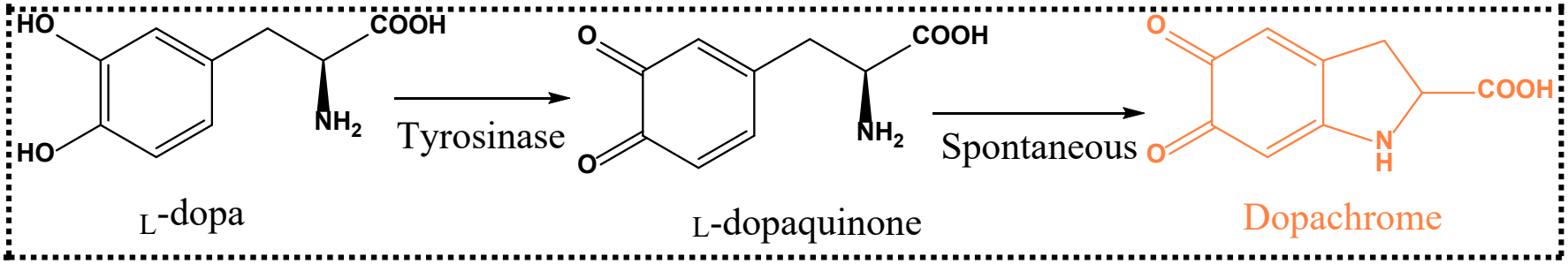
Mechanism of dopa oxidase assay.

The dopa oxidase assay relies on the accurate detection of dopachrome production. However, recent studies demonstrated that the dopachrome is unstable and may degrade within 2∼3 min after formation. In order to assess stability, the absorbance change was recorded over 60 min incubation with different concentration of enzyme. Dopachrome formation was seen to increase significantly during the first 10 to 15 minutes (**Figure 4**). After that, the accumulated dopachrome started to degrade slowly until the end of the incubation period. Thus, for the reported routine dopa oxidase assay, inhibition measurements should only be taken up to the 20-minute time point; in general, the assay needs to be more accurate and have greater sensitivity.

**Figure 4.**
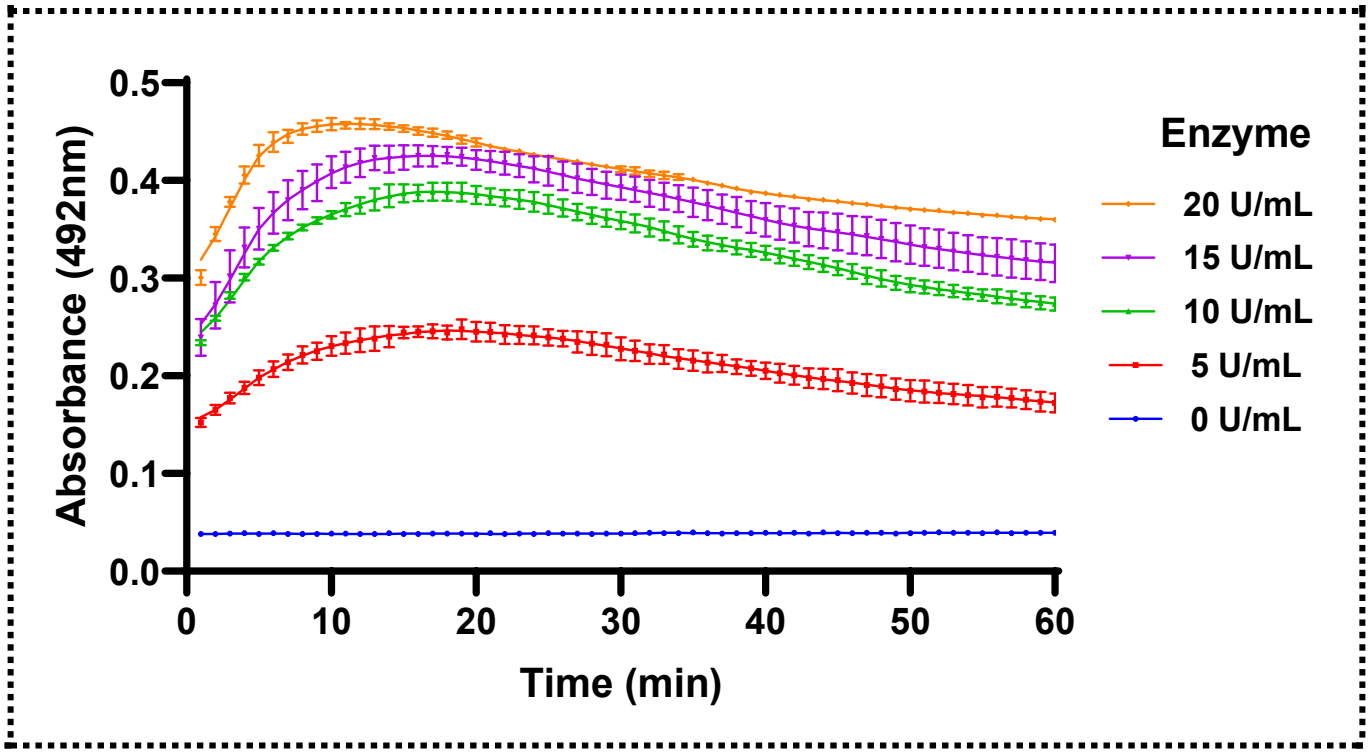
Formation of dopachrome in dopa oxidase assay detected at 492 nm. Dopachrome started to degrade after about 20 min incubation.

#### MBTH assay for detecting product formation

Due to the low sensitivity and rapid decomposition of dopachrome in the dopa oxidase assay, an alternative assay was introduced in 1991 that employs 3-methyl-2-benzothiazolinone hydrazone (MBTH) as a potentiator. MBTH can trap L-dopaquinone and form a dark pink pigmented product (**Figure 5**). This reaction is fast and has high sensitivity with an accurate and quantitative measure. For our studies, mushroom tyrosinase was used for the preliminary compound screening rather than human tyrosinase, but this assay was conducted at 37°C to mimic human body temperature.

**Figure 5.**
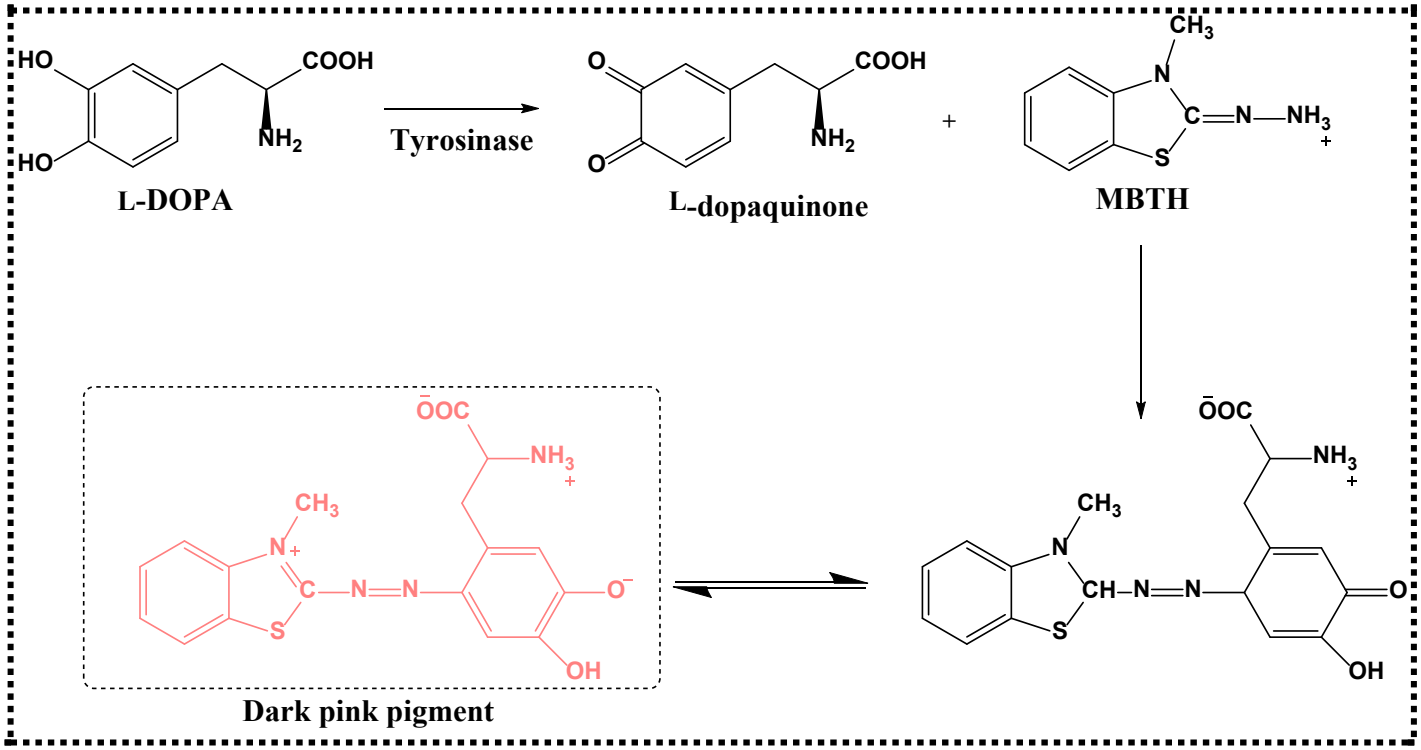
Reactions in the MBTH assay (adapted from Figure 1 of Alison J. Winder and Henry Harris. L-DOPA: L-3,4-dihydroxyphenylalanine; MBTH: 3-methyl-2-benzothiazolinone hydrazone.

When MBTH is added as a potentiator, the L-dopaquinone is captured by MBTH to form a dark pink pigment with an absorbance of 505 nm. The product is more stable and possesses a stronger absorbance compared to direct measurement of dopachrome. The absorbance of the final dark pink pigment was with different concentrations of the enzyme (5 U/mL to 20 U/mL) and a specific concentration of substrate (625 µM) (**Figure 6**). Noticeably, there was no degradation of product over the 60 min measurement period.

**Figure 6.**
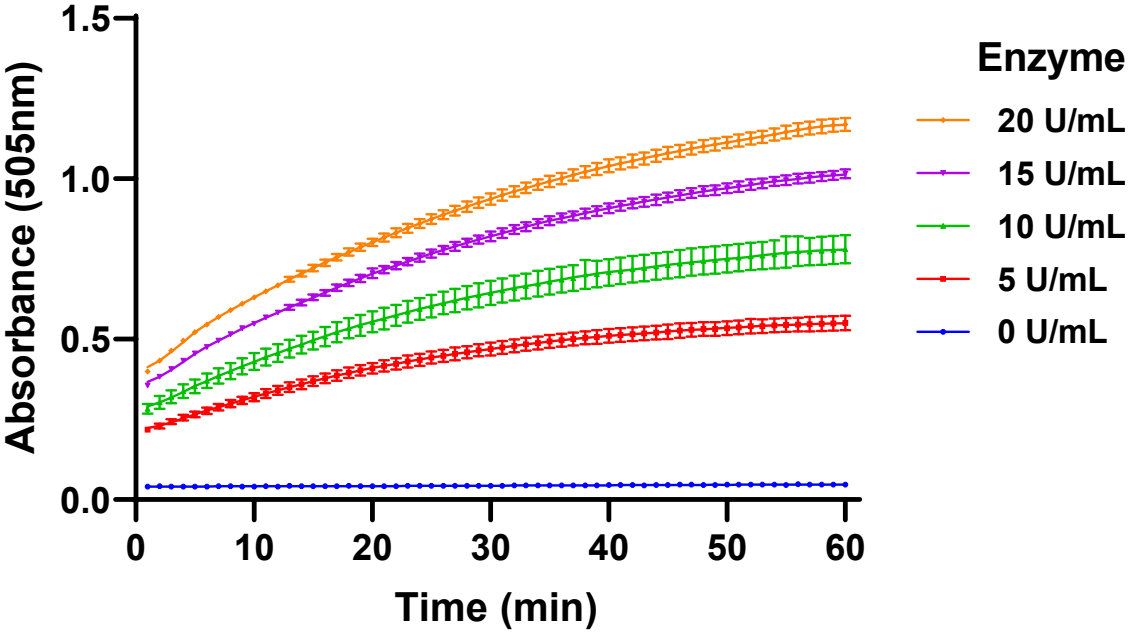
Formation of the pigment from L-dopa oxidation in MBTH assay. The absorbance of dark pink pigment was observed over 60 min. The appearance of the product was fast in the first 20 minutes and became slow in the following 40 minutes.

### 3.3 Tyrosinase Enzyme Kinetics

#### Characterisation of mushroom tyrosinase

The *K*_m_, and Vmax values of commercial mushroom tyrosinase were calculated using the Michaelis–Menten equation (**Figure 7**). With the L-DOPA as the substrate, the maximum rate of enzyme-catalyzed reaction *V*_max_ was at 0.02 nmol/s, and the concentration of substrate, which permits the enzyme to achieve half *V*_max_, *K*_m_, was at 183 µM.

**Figure 7.**
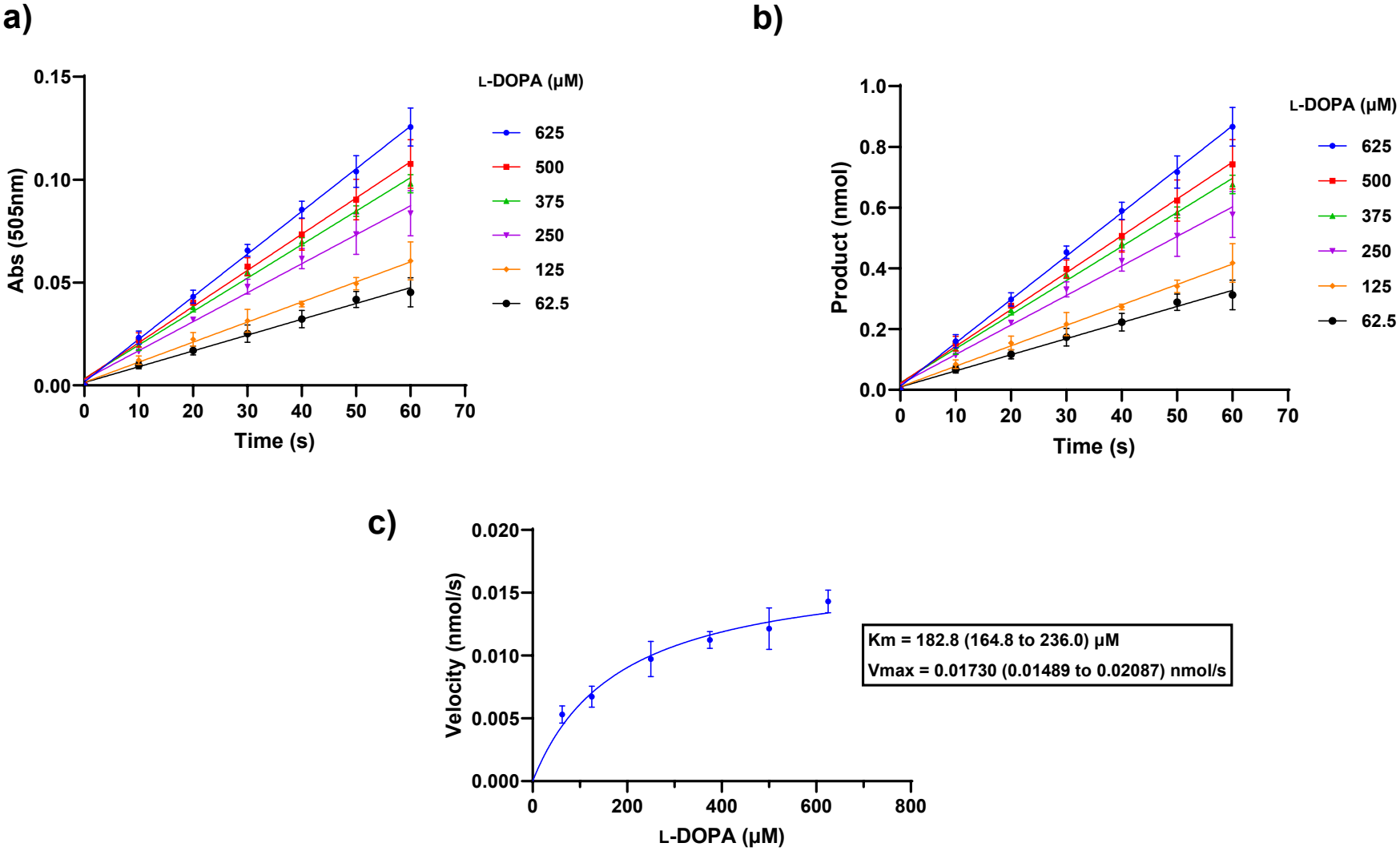
Enzyme kinetics of the purified mushroom tyrosinase. The kinetics was studied in six concentrations (62.5, 125, 250, 375, 500 and 625 µM) of L-DOPA as the substrate. The data represent mean ± SE from three independent experiments.

Similarly, the purified bTYR was characterised by Michaelis–Menten equation (**Figure 8**). With L-DOPA as the substrate, the maximum rate of enzyme-catalyzed reaction V_max_ was at 0.006 nmol/s, and *K*_m_ was at 247 µM.

**Figure 8.**
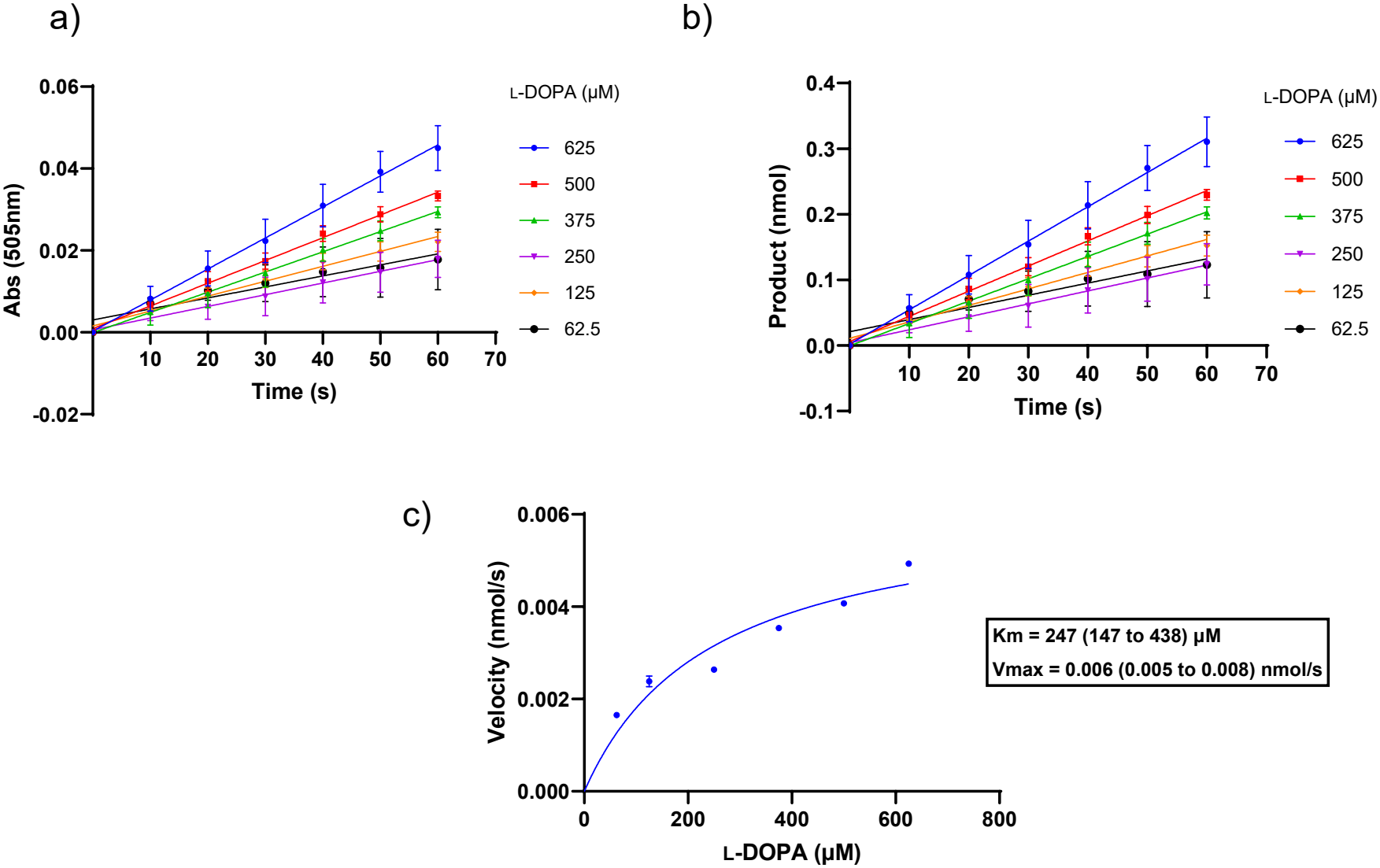
Enzyme kinetics of the purified bTYR. The kinetics was studied in six concentrations (62.5, 125, 250,4 375, 500 and 625 µM) of L-DOPA as the substrate. The data represent mean ± SE from three independent experiments.

Finally, the *K*_m_ and *V*_max_ values of the cleaved and purified hTYR protein were determined by Michaelis–Menten equation (**Figure 9**). With L-DOPA as the substrate, the maximum rate of enzyme-catalyzed reaction *V*_max_ was at 0.006 nmol/s, and the concentration of substrate *K*_m_, which permits the enzyme to achieve half *V*_max_, was at 302 µM. The *K*_m_ is comparable to the reported value.^22^

**Figure 9.**
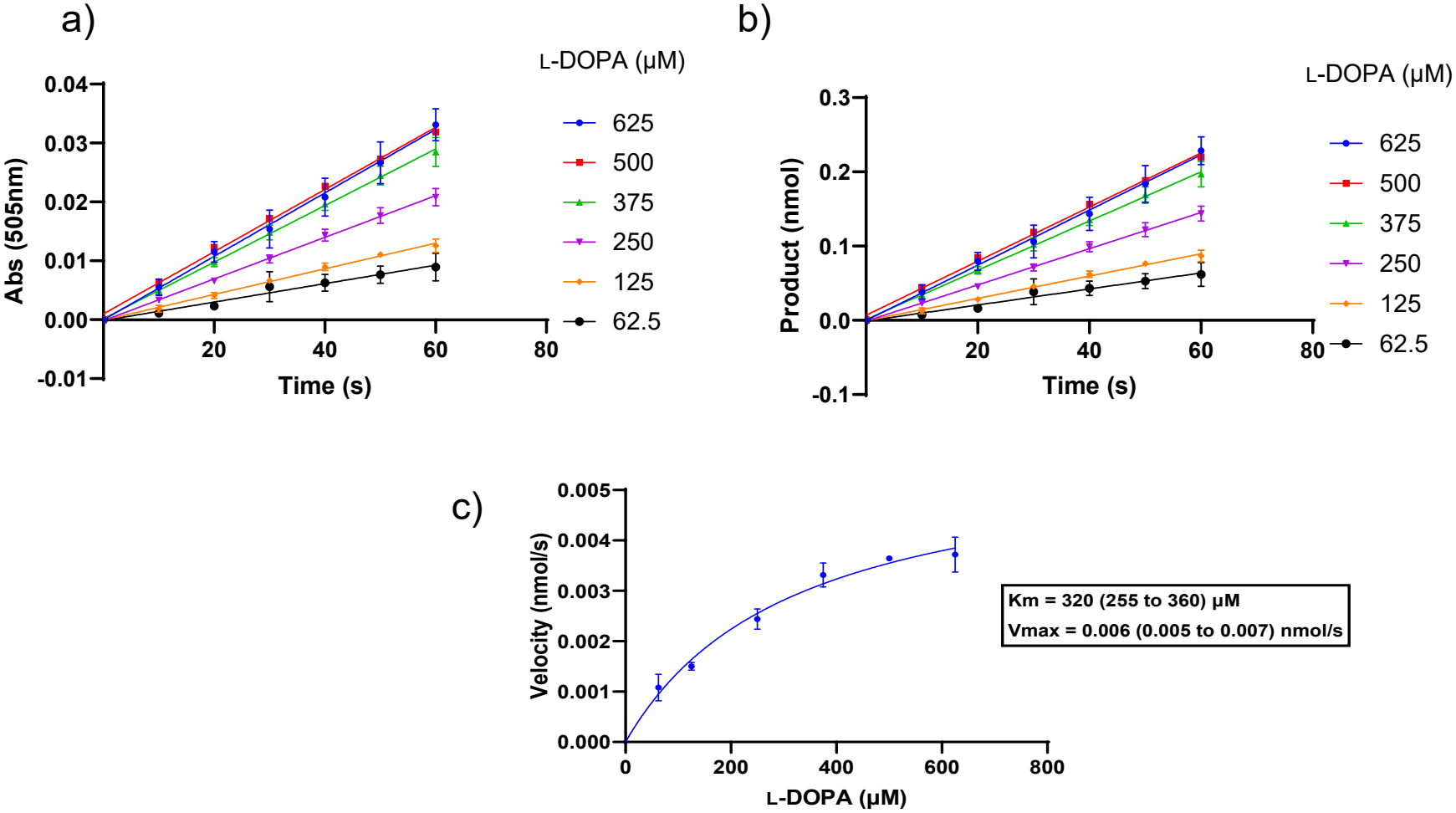
Enzyme kinetics of the purified hTYR. The kinetics was studied in six concentrations (62.5, 125, 250, 375, 500 and 625 µM) of L-DOPA as the substrate. The data represent mean ± SE from three independent experiments.

#### Effect of DMSO on Enzyme Activity

Due to the poor aqueous solubility of many test inhibitors, 100% dimethyl sulfoxide (DMSO) was used to prepare the stock solution and dilutions. In the MBTH assay, the impact of DMSO on enzyme activity was examined (**Figure 10**). Initially, the presence of DMSO in the mixture made of substrate L-DOPA (625 µM) and enzyme mushroom tyrosinase (15 U/mL) only was examined. When L-DOPA was the substrate, 5% DMSO in the final mixture was acceptable because there was no significant difference in mushroom tyrosinase activity between the treatment group with 5% DMSO and the control group, but at higher concentrations (>10%) a significant reduction in activity was observed. Therefore assays used a maximum of 10% DMSO.

**Figure 10.**
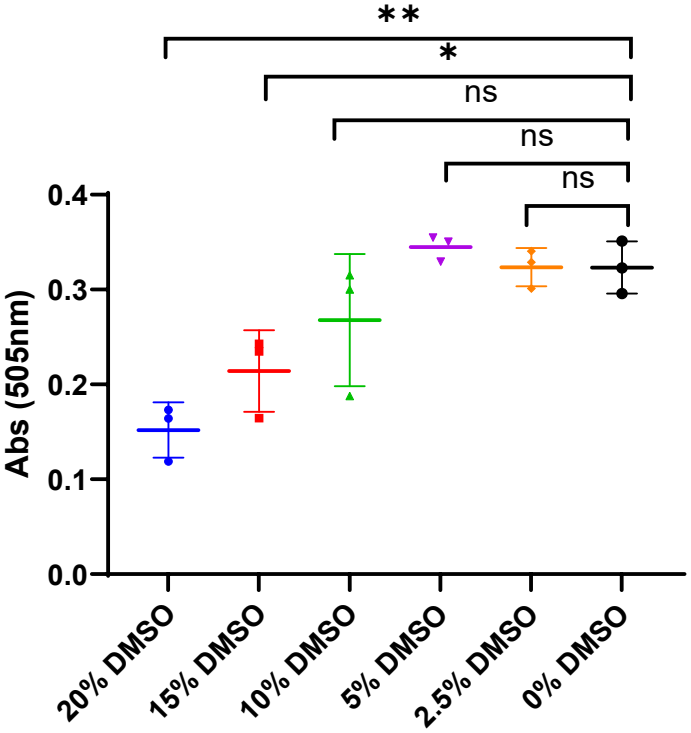
Impact of the use of DMSO on mushroom tyrosinase activity. The absorbance of the treatment group with 2.5% to 20% of DMSO in the final mixture was compared with the absorbance control group without DMSO.

### 3.4 Comparison of hTYR, mTYR and bTYR inhibitory activity of inhibitors

The inhibitory activities of a set of commercially available reported inhibitors (**Figure 11**) were tested against hTYR, mTYR, and bTYR using the MBTH assay. These included kojic acid **8**, a common mTYR inhibitor, as the positive control, skin whiteners hydroquinone **25** and β-arbutin and previously reported hTYR inhibitors rucinol **1**, 4-hexyl rucinol **2**, and thiamidol **3**), An additional thirteen potential inhibitors were identified from *SciFinder* (compounds **4-7** and **9-20**), selecting compounds possessing the same resorcinol ring substructure found in many of the reported inhibitors, as well as the natural substrate L-DOPA. Other potential inhibitors (compounds **21**-**28**) with one or more phenolic functional groups were also selected (see **Figure 10**).

The selected compounds were first tested against mTYR for an initial screen. Compounds **9-28**, showing neglectable inhibition (lower than 20% inhibition at 800 µM), were not further tested against hTYR and bTYR, due to the limited quantities of purified enzyme available. Among test compounds **1**-**8**, thiamidol (**3**) was the most potent hTYR inhibitor (**Table 2**), but possessed only moderate mTYR inhibitory activity and poor inhibition against bTYR. The most potent mTYR inhibitor, 4-hexylresorcinol (**2**), showed moderate hTYR and bTYR inhibitory activity. Kojic acid (**8**), as the positive control, had the highest bTYR inhibitory activity, but it showed moderate inhibition against mTYR and low inhibitory activity against hTYR. Notably, no clear correlation in inhibitory activity was observed among mTYR, hTYR and bTYR, indicating that the current strategy of developing hTYR inhibitors from mTYR SAR is not applicable.

**Figure 10.**
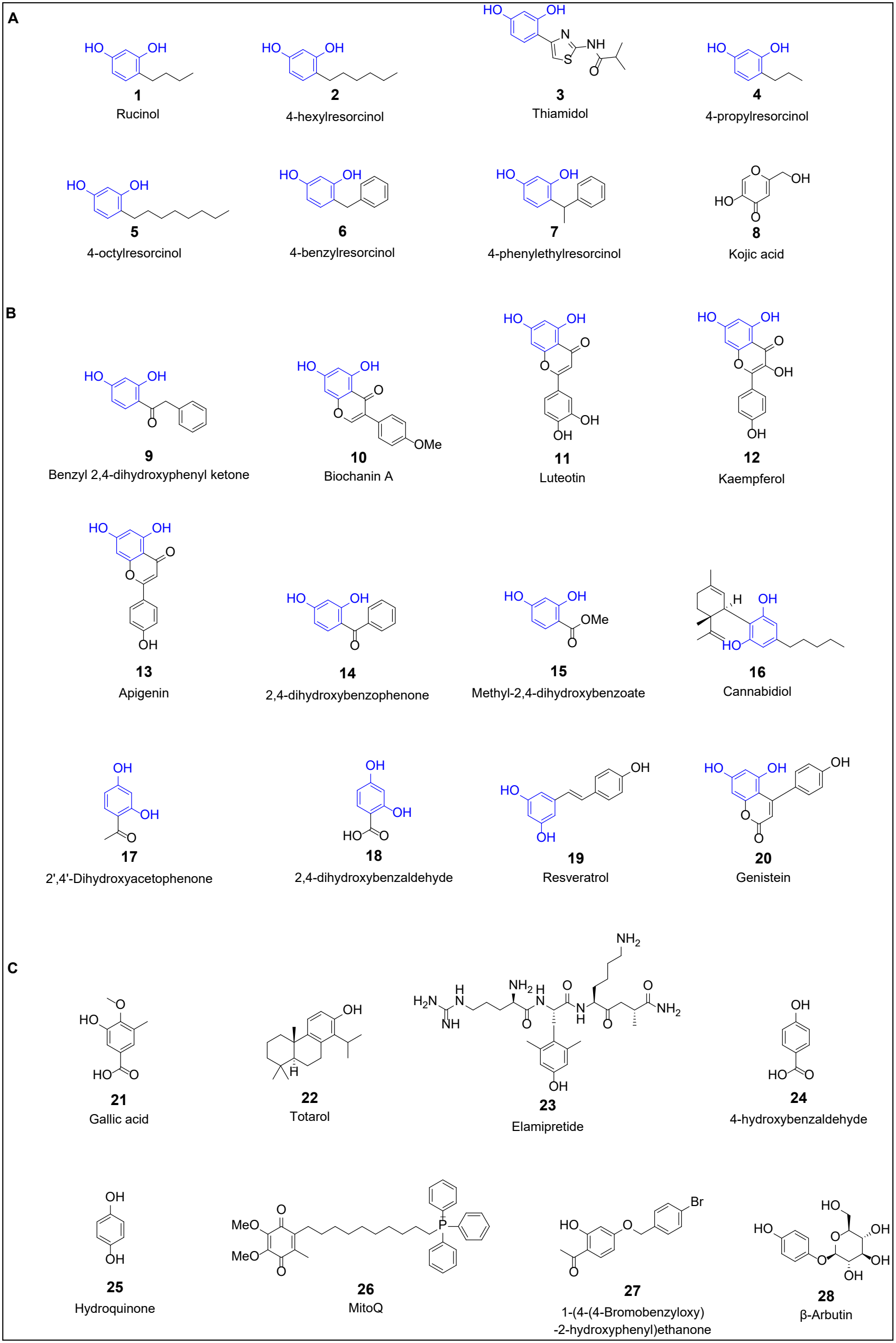
Selected compounds for TYR inhibitory screening.

**Figure 11.**
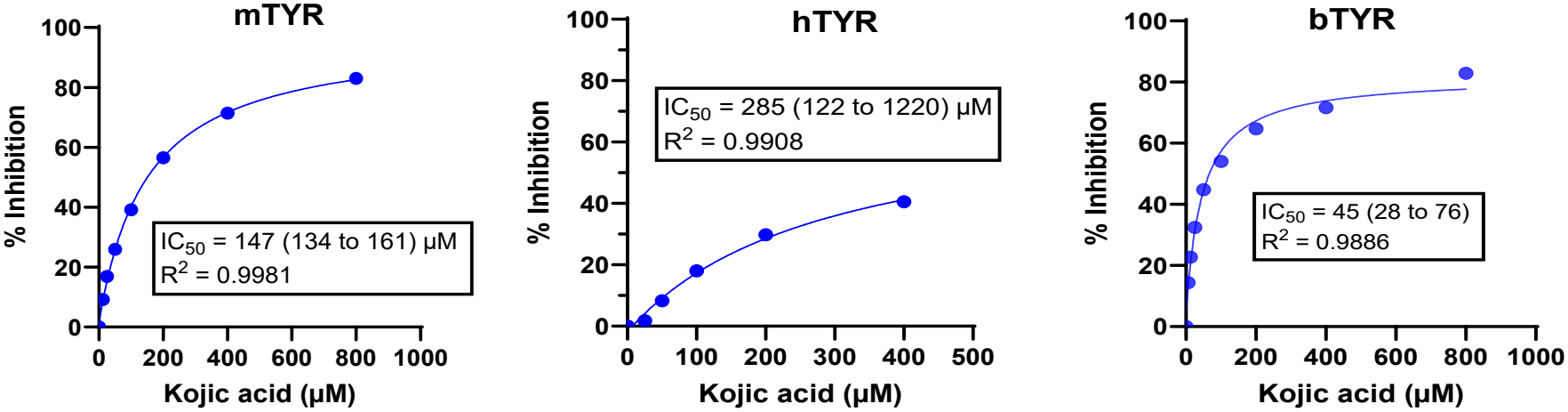
The half maximal inhibitory concentration of kojic acid against mTYR, hTYR, and bTYR.

**Table 2.** Comparison of TYR inhibitory activity against mTYR, hTYR and bTYR.

| **Compound** | **Names** | **Structure** | **inhibitory activity IC<sub>50</sub> (µM)** |  |  |
|  |  |  | **hTYR** | **mTYR** | **bTYR** |
|---|---|---|---|---|---|
| 1 | rucinol |  | 68 ± 6 | 0.4 ± 0.1 | 235 ± 16 |
| 2 | 4-hexylresorcinol |  | 73 ± 8 | 0.3 ± 0.1 | 93 ± 12 |
| 3 | thiamidol |  | 2 ± 1 | 28 ± 2 | > 200 |
| 4 | 4-propylresorcinol |  | 60 ± 8 | 0.6 ± 0.1 | 271 ± 20 |
| 5 | 4-octylresorcinol |  | 16 ± 2 | 0.4 ± 0.1 | > 200 |
| 6 | 4-benzylresorcinol |  | 12 ± 3 | 1.5 ± 0.1 | 68 ± 8 |
| 7 | 4-phenylresorcinol |  | 149 ± 10 | 17 ± 2 | 98 ± 10 |
| 8 | kojic acid |  | 285 ± 16 | 147 ± 3 | 45 ± 4 |

## 4. Conclusion

Tyrosinase assays are widely used to assess potential inhibitors for human therapeutic applications, but often rely on mushroom tyrosinase using sub-optimal assays. Our studies show that the DOPA oxidase assay has low sensitivity and accuracy due to rapid decomposition of the measured product, with the MBTH providing more robust results. The MBTH methodology was further optimised by identifying the optimal assay temperature and concentration of the assay components, including the substrate L-DOPA, the enzyme mushroom tyrosinase, and the assay indicator MBTH.

We successfully expressed and purified a truncated hTYR (19-456), which includes an intra-melanosomal domain and has an equivalent construct to successfully crystallized human TYRP1, using the Bac-to-Bac® baculovirus expression system. hTYR was produced at 2 mg/L with >90% purity. The cleaved and purified protein was characterised with *V_max_* at 0.006 nmol/s, and *K_m_* of L-DOPA at 302 µM. A bTYR was also expressed, while mTYR was purchased. The inhibition of these three isoforms was compared across a set of known and potential new inhibitors. Amongst the compounds tested, thiamidol was the most efficient inhibitor of hTYR, with an IC_50_ of 2 μM and 90% enzyme inhibition of hTYR at concentrations above 50 μM. The resorcinol derivatives 4-propylresorcinol, rucinol, 4-hexylresorcinol, 4-octylresorcinol, 4-benzylresorcinol, and 4-phenylethylresorcinol had IC_50_ values of 60 μM, 68 μM, 73 μM, 16 μM, 12 μM, and 149 μM, respectively. With an IC_50_ of about 147 μM, kojic acid was 74 times less potent than thiamidol against hTYR. Kojic acid did not completely inhibit hTYR in the concentration range tested. Thiamidol therefore represents a promising lead for further optimisation to improve potency and drug-like properties. Ideally, an alternative to the bis-phenol warhead would be identified to reduce metabolic liabilities.

Although hTYR, mTYR, and bTYR share a conserved active site, they have low overall identities regarding enzyme sequences and the potency of inhibitors varies, indicating that targeting these proteins requires different molecular motifs. Importantly, these studies highlight that employing mushroom tyrosinase as a model for the routine screening of inhibitors (as seen in almost all published literature) is not promising for obtaining genuine human tyrosinase inhibitors. Therefore, it is critical to produce hTYR in pure and high yield for screening active inhibitors.

## Acknowledgments

We acknowledge the Protein Expression Facility (PEF) at The University of Queensland for their technical assistance and production of the recombinant proteins used in this study.

## Supplementary Information

### S1. Human tyrosinase gene including the Histag (hTYR-His)

Originally, hTYR (19-456) was ordered from Genscript and amplified for cloning into pBAC_gp67_10xHis vector using the following primers: (fwd: ATCA GGATCCCATTT CCCAAGGGCCTGCGTCAGTAGCAAGAATCTGATGG; rev: ATCG ctcgag cccctggaaatacagattctc GTCGGAGTCCTGCAGATAACTGTAATCGTAACC). These primers attach a 5’ BamHI restriction site and, a 3’ TEV cleavage site and XhoI restriction site to the PCR product. However, this construct did not work, so the hTYR-TEV-10xHis gene was subcloned into pFastbac by amplifying it using the following primers: (fwd1: GTTTTTATGGTCGTATACATTTCTTACATCTATGCGCATTTCCCAAGGGCCTGCGTCAGTAGCAAGAAT CT; fwd2: GGTA GGATCC GCCACC ATGAAATTCTTAGTCAACGTTGCCCTTGTTTTTATGGTCGTATACATTTCT TACATCTATGCGCATTTCC; rev: ATCG tctaga TCAGTGATGGTGATGGTGATGGTGATGGTGATGCtcgagcccc) attaching the 5’ HBM signal sequence and a 3’ XbaI restriction site.

**Figure S1.**
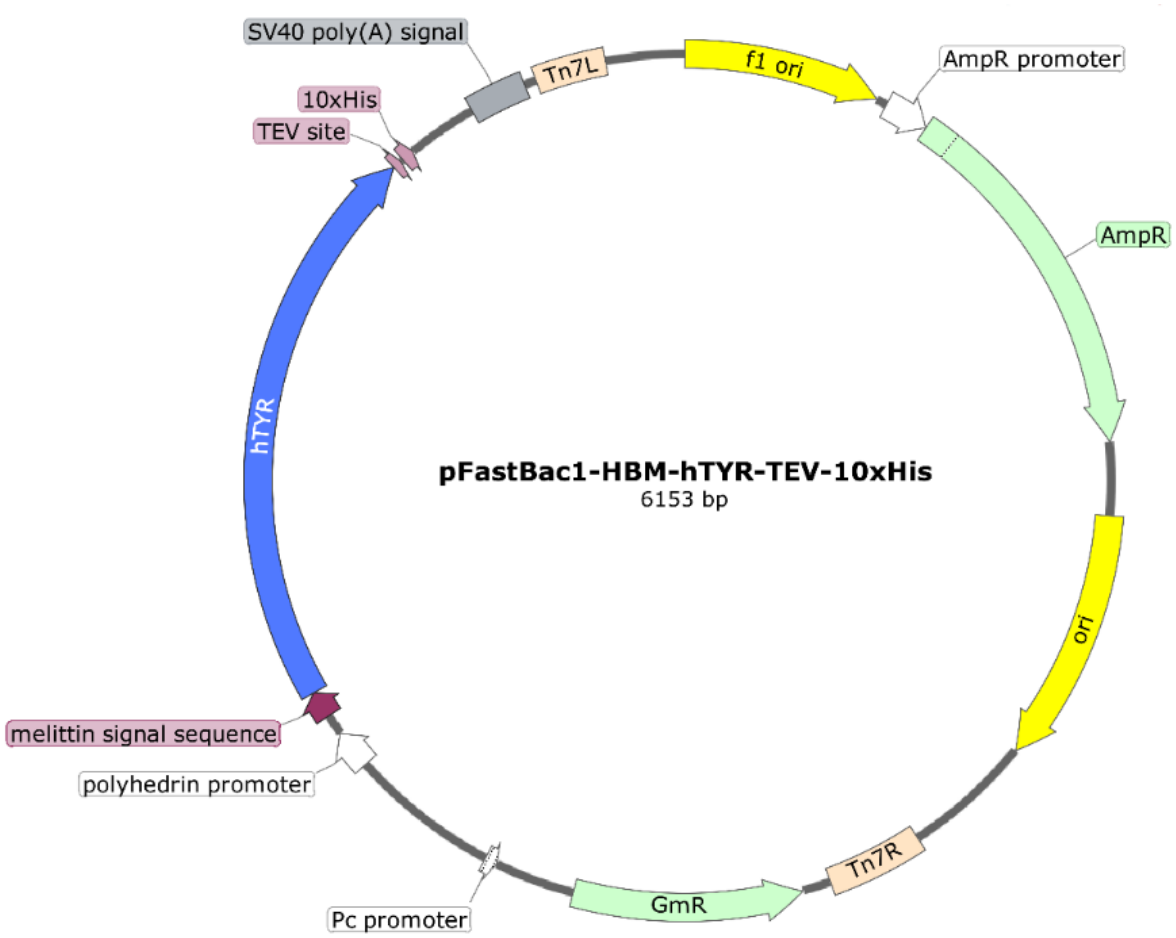
Plasmid design

### S2. Human Tyrosinase Expression

Expression optimisation of hTYR was performed in two cell lines (Sf9 and High Five^TM^), two different temperatures (27°C and 21°C), four harvest time points (48hpi and 72hpi for 27°C; 96hpi and 120hpi for 21°C) and analysed by SDS and Western blot (**Figure S2**). Signs of infection (noted as increased cell diameter and decreased viable cell density and viability) were observed in all groups under all conditions tested (**Table S1**). Cell pellet and supernatant samples from the expression optimisation were analysed on SDS-PAGE gel and Western blot. The SDS-PAGE gel was transferred onto the PVDF membrane using iBlot® Western blotting system (Life Technologies) and probed with an Anti-His-HRP (C-terminal) antibody at a dilution on 1:5,000 for 1 h. The expected size of intracellular hTYR (gp67 as a signal peptide) is 56.7 kDa.

**Table S1.** Cell infection kinetics results.

| **Cell line** |  | **Growth temperature (˚C)** | **Time of harvest (hpi)** | **Cell size (µm)** | **Total cell density (cells/mL)** | **Viable cell density (cells/mL)** | **Viability (%)** |
|---|---|---|---|---|---|---|---|
| **Sf9** | Control | 27 | 48 | 11.2 | 1.28 x10<sup>7</sup> | 1.20 x10<sup>7</sup> | 94 |
|  |  | 21 | 72 | 11.5 | 1.8 x10<sup>7</sup> | 1.68 x10<sup>7</sup> | 94 |
|  |  | 27 | 96 | 11.2 | 8.0 x10<sup>6</sup> | 8.0 x10<sup>6</sup> | 98 |
|  |  | 21 | 120 | 11.3 | 8.8 x10<sup>6</sup> | 8.4 x10<sup>6</sup> | 91 |
|  | hTYR | 27 | 48 | 13.6 | 4.4 x10<sup>6</sup> | 3.5 x10<sup>6</sup> | 81 |
|  |  | 21 | 72 | 14.0 | 4.7 x10<sup>6</sup> | 2.8 x10<sup>6</sup> | 60 |
|  |  | 27 | 96 | 13.5 | 4.2 x10<sup>6</sup> | 2.6 x10<sup>6</sup> | 63 |
|  |  | 21 | 120 | 14.5 | 4.3 x10<sup>6</sup> | 1.5 x10<sup>6</sup> | 35 |
| **High Five<sup>TM</sup>** | Control | 27 | 48 | 14.3 | 6.4 x10<sup>6</sup> | 6.3 x10<sup>6</sup> | 98 |
|  |  | 21 | 72 | 14.5 | 6.6 x10<sup>6</sup> | 5.9 x10<sup>6</sup> | 90 |
|  |  | 27 | 96 | 16.0 | 5.1 x10<sup>6</sup> | 4.8 x10<sup>6</sup> | 93 |
|  |  | 21 | 120 | 13.5 | 9.0 x10<sup>6</sup> | 6.8 x10<sup>6</sup> | 75 |
|  | hTYR | 27 | 48 | 16.8 | 3.0 x10<sup>6</sup> | 2.6 x10<sup>6</sup> | 85 |
|  |  | 21 | 72 | 15.8 | 3.3 x10<sup>6</sup> | 1.3 x10<sup>6</sup> | 40 |
|  |  | 27 | 96 | 15.1 | 2.6 x10<sup>6</sup> | 1.3 x10<sup>6</sup> | 50 |
|  |  | 21 | 120 | 12.7 | 2.5 x10<sup>6</sup> | 6.2 x10<sup>6</sup> | 25 |

**Figure S2.**
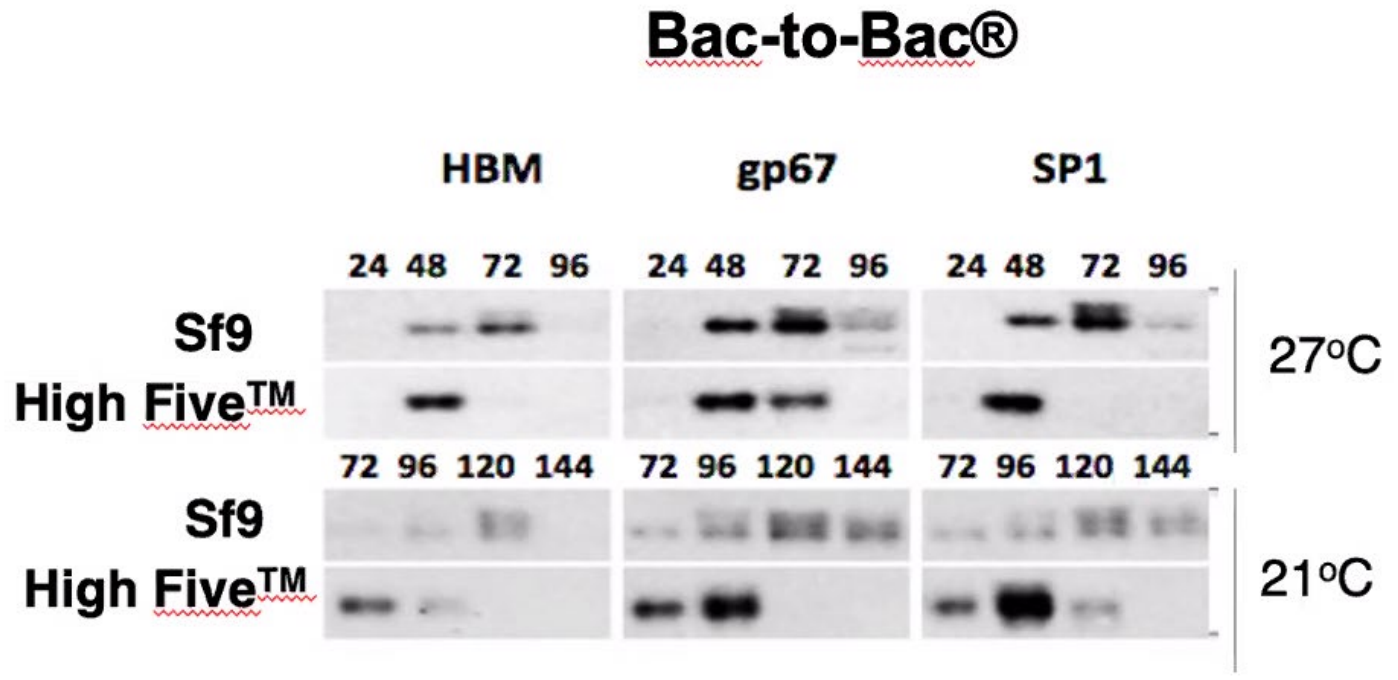
Expression optimisation with Bac-to-Bac® baculovirus expression system

A significant band of the expected size was observed in the cell pellet fraction analysed by SDS and Western blot in both cell lines (**Figure S3**, lanes 4, 6, 8 and 10 for Sf9; lanes 15, 17, 19 and 21 for High Five^TM^). Multiple higher molecular bands were detected by Western blot analysis in all conditions tested in both cell lines (**Figure S3B**). These bands appear product-related, as no corresponding bands were detected in the control samples for either cell line (**Figure S3B**, lanes 2-3 and 13-14). Lower molecular bands at 40 kDa, 30 kDa and 10 kDa were detected in the High Five^TM^ cell line and may correspond to degradation products. The expected size of secreted hTYR (gp67 as a signal peptide) is 52.6 kDa. Despite the presence of a signal peptide in the construct design, no protein was detected by western blot analysis in the supernatant samples (**Figure S3B**). This indicates that the target protein is fully retained within the cells under the conditions tested. Thus, the optimal condition for the intracellular protein expression is in the High Five^TM^ cell line cultured at 27°C, 72 hpi (**Figure S3B**, lane 17). No optimal condition was identified for the secreted protein expression, as no secretion was observed.

**Figure S3.**
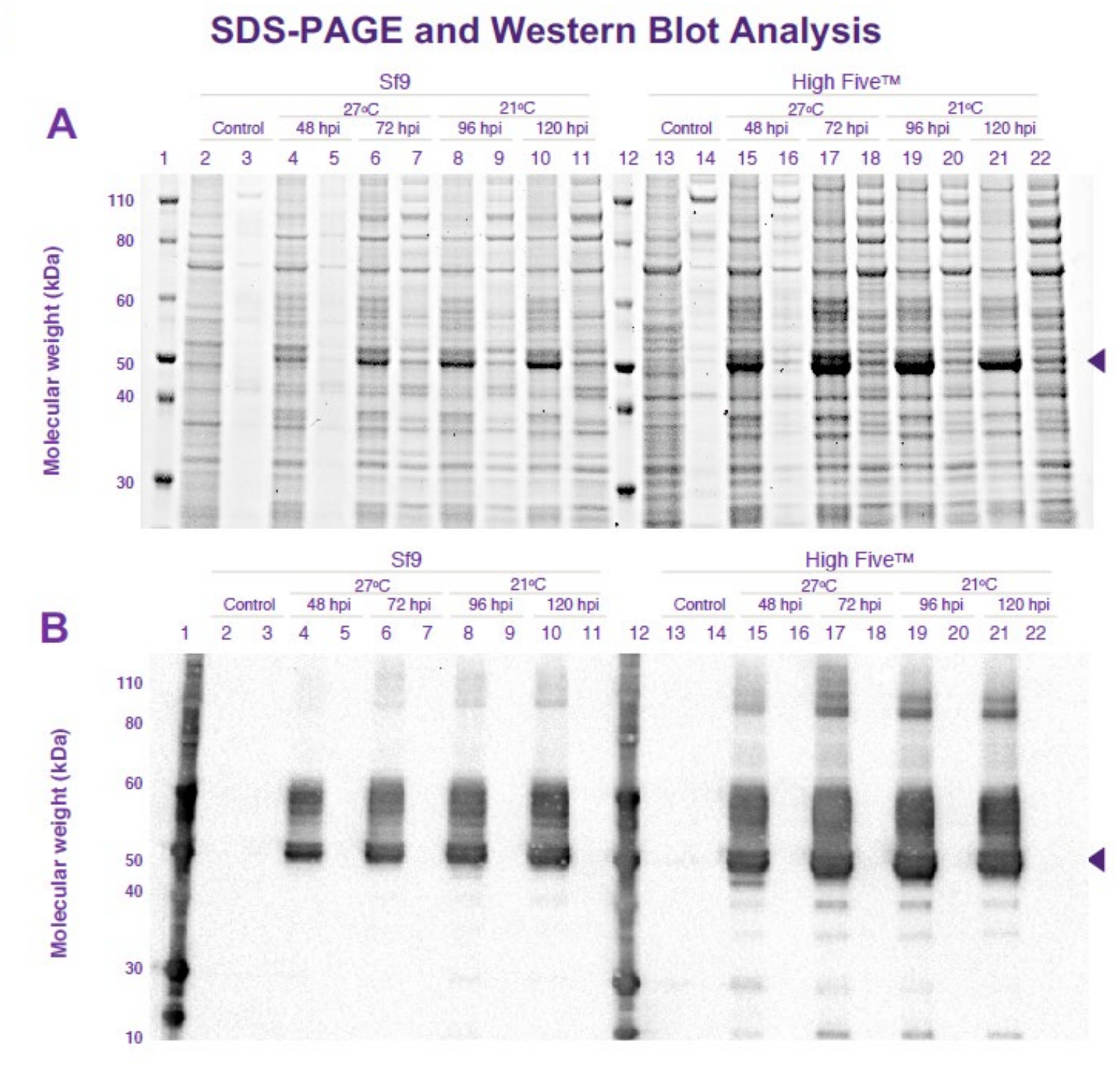
Expression optimisation results analysed by (A) SDS-PAGE and (B) Western blot. The expected size of full-length intracellular or secreted protein is 56.7 kDa and 52.6 kDa, respectively. The purple arrow indicates the protein of interest. Lane 1, Novex® Sharp Pre-stain MW (MW) ladder; lane 2, control Sf9 27°C, 48 hpi cell pellet; lane 3, control Sf9 27°C, 48 hpi supernatant; lane 4, Sf9 27°C, 48 hpi cell pellet; lane 5, Sf9 27°C, 48 hpi supernatant; lane 6, Sf9 27°C, 72 hpi cell pellet; lane 7, Sf9 27°C, 72 hpi supernatant; lane 8, Sf9 21°C, 96 hpi cell pellet; lane 9, Sf9 21°C, 96 hpi supernatant; lane 10, Sf9 21°C, 120 hpi cell pellet; lane 11, Sf9 21°C, 120 hpi supernatant; lane 12, Novex® sharp pre-stain MW ladder; lane 13, control High Five^TM^ 27°C, 48 hpi cell pellet; lane 14, control High Five^TM^ 27°C, 48 hpi supernatant; lane 15, High Five^TM^ 27°C, 48 hpi cell pellet; lane 16, High Five^TM^ 27°C, 48 hpi supernatant; lane 17, High Five^TM^ 27°C, 72 hpi cell pellet; lane 18, High Five^TM^ 27°C, 72 hpi supernatant; lane 19, High Five^TM^ 21°C, 96 hpi cell pellet; lane 20, High Five^TM^ 21°C, 96 hpi supernatant; lane 21, High Five^TM^ 21°C, 120 hpi cell pellet; lane 22, High Five^TM^ 21°C, 120 hpi supernatant.

To improve the secretion of the protein of interest, the signal peptide was changed from gp67 to an HBM signal peptide, and the expression system was altered from flashBACULTRA to Bac-to-Bac. Expression optimisation of hTYR was performed as mentioned previously. Signs of infection (noted as increased cell diameter and decreased cell density and viability) were observed under all conditions tested (**Table S2).**

**Table S2.**
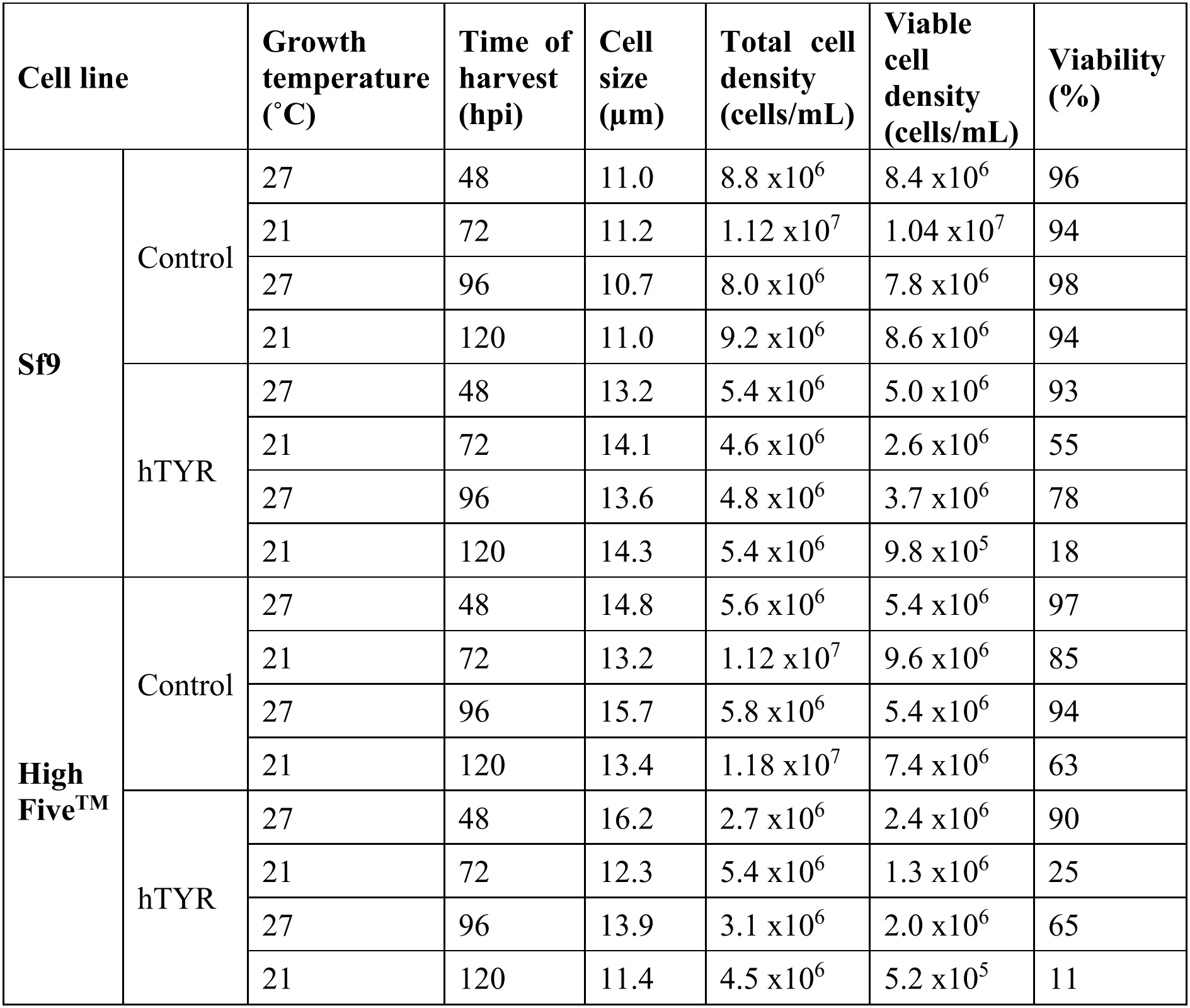
Cell infection kinetics results.

Cell pellet and supernatant samples from the expression optimisation were analysed on SDS-PAGE gel and Western blot. As mentioned, the SDS-PAGE gel was transferred onto the PVDF membrane using iBlot® Western blotting system and probed with an Anti-His-HRP (C-term.) antibody. The expected size of intracellular hTYR (HBM as a signal peptide) is 54.9 kDa. A predominant band of the expected size was observed in the cell pellet fraction analysed by SDS and Western blot in both cell lines (**Figure S4**, lanes 6, 8 and 10 for Sf9; lanes 15, 17, 19 and 21 for High Five^TM^). Multiple higher MW (MW) bands were detected by Western blot analysis in all conditions tested in both cell lines (**Figure S4B**). These bands appear product-related, as no corresponding bands were detected in the control samples for either cell line (**Figure S4B**, lanes 2-3 and 13-14). Lower molecular bands at 30 kDa were detected in both cell lines in the intracellular fraction and may correspond to degradation products. The expected size of secreted hTYR (HBM as a signal peptide) is 52.5 kDa. A higher MW band was observed in the supernatant fraction analysed by Western blot (**Figure S4B**, lanes 5, 7, 9 and 11 for Sf9; lanes 16, 18, 20 and 22 for High Five^TM^) in both cell lines as the protein is supposed to be heavily glycosylated. The optimal condition for the secreted protein expression is in the Sf9 cell line cultured at 27°C, 72 hpi (**Figure S4**, lane 7), as product degradation was observed in the High Five^TM^ cell line at 120 hpi.

**Figure S4.**
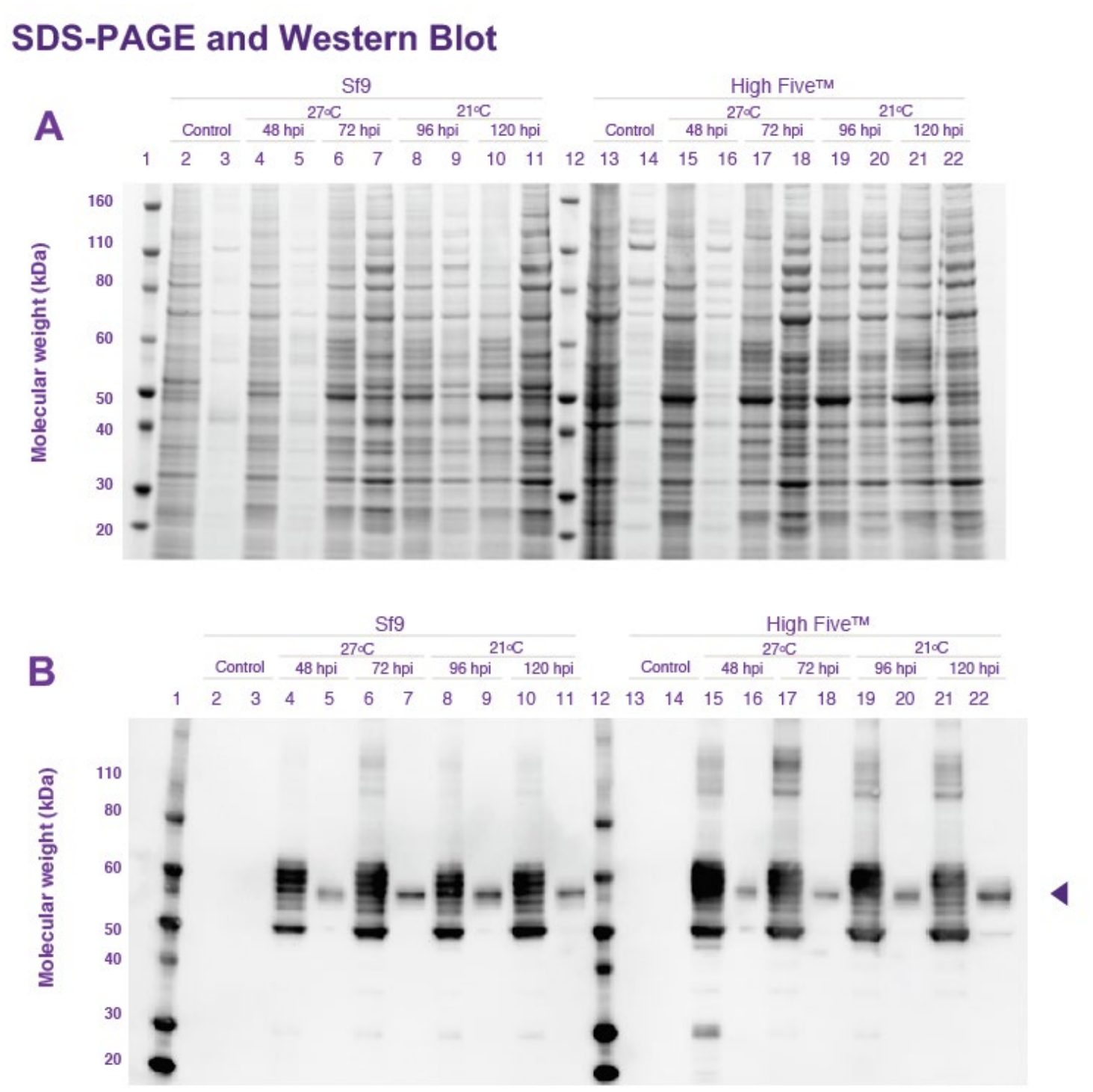
Modified Expression optimisation results by (A) SDS-PAGE and (B) Western blot. The expected size of full-length intracellular or secreted protein is 54.9 kDa and 52.5 kDa, respectively. The purple arrow indicates the protein of interest. Lane 1, Novex® Sharp Pre-stain MW ladder; lane 2, control Sf9 27°C, 48 hpi cell pellet; lane 3, control Sf9 27°C, 48 hpi supernatant; lane 4, Sf9 27°C, 48 hpi cell pellet; lane 5, Sf9 27°C, 48 hpi supernatant; lane 6, Sf9 27°C, 72 hpi cell pellet; lane 7, Sf9 27°C, 72 hpi supernatant; lane 8, Sf9 21°C, 96 hpi cell pellet; lane 9, Sf9 21°C, 96 hpi supernatant; lane 10, Sf9 21°C, 120 hpi cell pellet; lane 11, Sf9 21°C, 120 hpi supernatant; lane 12, Novex® sharp pre-stain MW ladder; lane 13, control High Five^TM^ 27°C, 48 hpi cell pellet; lane 14, control High Five^TM^ 27°C, 48 hpi supernatant; lane 15, High Five^TM^ 27°C, 48 hpi cell pellet; lane 16, High Five^TM^ 27°C, 48 hpi supernatant; lane 17, High Five^TM^ 27°C, 72 hpi cell pellet; lane 18, High Five^TM^ 27°C, 72 hpi supernatant; lane 19, High Five^TM^ 21°C, 96 hpi cell pellet; lane 20, High Five^TM^ 21°C, 96 hpi supernatant; lane 21, High Five^TM^ 21°C, 120 hpi cell pellet; lane 22, High Five^TM^ 21°C, 120 hpi supernatant.

### S3. hTYR Scale-up production and purification

Initial scale-up production was conducted based on the optimal condition for the secreted hTYR expression. hTYR was expressed in 2L Sf9 cell culture at 27°C and harvested at 72 hpi. At the time of harvest, the cell culture exhibited a total cell density of 3.6 x 10^6^ cells/mL, viable cell density of 1.9 x 10^6^ cells/mL and viability of 53 %. These densities are lower than the ones observed during the expression optimisation, where the total cell density was 4.6 x 10^6^ cells/mL and the viable cell density was 2.6 x 10^6^ cells/mL; however, cell viability remained the same (55 %). This might be due to an increased MOI during the scale-up of protein production. The expected size of intracellular hTYR is 54.9 kDa. A predominant band of the expected size was observed in the cell pellet fraction analysed by SDS-PAGE and Western blot (**Figure S5**, lane 4), which correlates with the previous results observed on the expression optimisation report. Multiple higher MW bands were detected by Western blot analysis (**Figure S5B**, lane 4). These bands appear product-related, as no corresponding bands were detected in the control samples for either cell line (**Figure S5B**, lane 2). The expected size of secreted hTYR is 52.5 kDa. A higher MW band was observed in the supernatant fraction analysed by Western blot (**Figure S5B**, lane 5). A 2L baculovirus/insect cell culture supernatant containing the protein of interest was harvested for downstream purification. The calculated size of secreted hTYR, including TEV cleavage and 10xHisTag, is 52.5 kDa. After cleavage, the theoretical size of secreted hTYR is 50.8 kDa.

**Figure S5.**
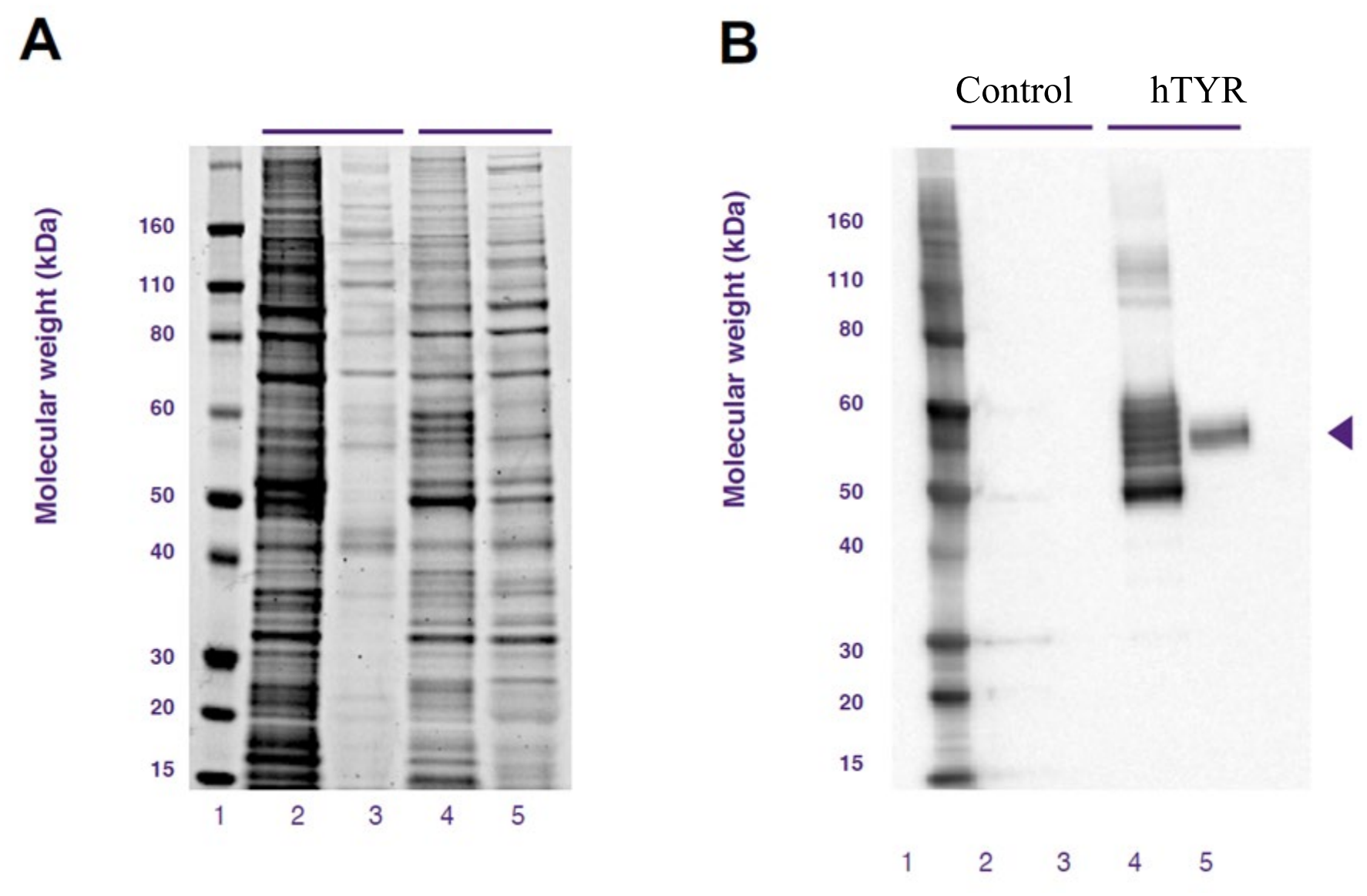
Scale-up production analysis by (A) SDS-PAGE and (B) Western blot. The expected size of full-length intracellular and secreted protein is 54.9 kDa and 52.5 kDa, respectively. The purple arrow indicates the protein of interest. Lane 1, Novex® sharp pre-stained protein standard; lane 2, control Sf9 27°C, 72 hpi cell pellet; lane 3, control Sf9 27°C, 72 hpi supernatant; lane 4, 2021-2004 Sf9 27°C, 72 hpi cell pellet; lane 5, 2021-2004 Sf9 27°C, 72 hpi supernatant. The secreted protein is supposed to be highly glycosylated, which will increase the actual MW.

However, the protein of interest is highly glycosylated, which will increase the actual MW. Insect cell supernatant was purified on a 5mL Histrap Excel column. The 10x Histag was cleaved off during dialysis ON. The cleaved fraction was separated from impurities, the cleaved tag and TEV protease during a 2^nd^ reverse mode purification step on a 1 mL Histrap HP column. After SDS-PAGE analysis, proteins were transferred to a membrane for western blotting analysis, in which only proteins containing a Histag were detected (**Figure S5**). hTYR in the insect cell supernatant (**Figure S5**, lane 1) is barely visible but detectable in Western Blot. The flow through after Histrap Excel first run and second run (**Figure S5**, lanes 2 and 3) lack a band in Western Blot, indicating all hTYR was bound to the column. To improve the purity, non-specifically bound proteins as impurities were removed after HisTrap Excel run 1&2 wash (**Figure S5**, lanes 4 and 5). Still, some of the target protein was lost, as indicated in Western Blot. After HisTrap Excel run 1&2 elution (**Figure S5**, lanes 6 and 7), the target protein was eluted from the column. As indicated on the SDS-PAGE, there is a lot of hTYR in this fraction but still quite a few contaminants. After ON cleavage with TEV (**Figure S5**, lane 8), comparing the size of the hTYR band in this lane with lanes 6 & 7, the protein got visibly smaller due to losing about 2-3 kDa when removing the tag. A significant band in this lane of the Western Blot indicates that there is still a substantial amount of uncleaved protein after the ON step. The band at around 30 kDa represents His-tagged TEV protease. The cleaved protein without Histag is invisible in Western Blot. After another 3 hours of cleavage by adding a fresh aliquot of TEV protease (**Figure S5**, lane 9), the amount of properly cleaved target protein was increased, indicated by a considerable loss in signal on the Western Blot in lane 9 compared to lane 8. The flow-through fraction of the 2^nd^ reverse mode Histrap step (**Figure S5**, lane 10) contains the cleaved target protein that does not have a Histag. There is no band in Western Blot. A second sample of the flow through (**Figure S5**, lane 11) was collected to check whether harsher washing conditions lead to a coelution of contaminants. As there was no coelution, the sample was combined into the final product. All impurities from the first step, including the TEV protease, were eluted following the 2^nd^ reverse mode Histrap elution (**Figure S5**, lane 12). As the cleaved and purified glycosylated hTYR is well above 95%, the flow-through of the second purification step at sufficient purity was concentrated to 2 mg/mL using a VivaSpin concentrator with a MW cut-off of 10 kDa. The yield of the cleaved and purified hTYR is about 3 mg per litre of culture, comparable to reported works.^23^

**Figure S5.**
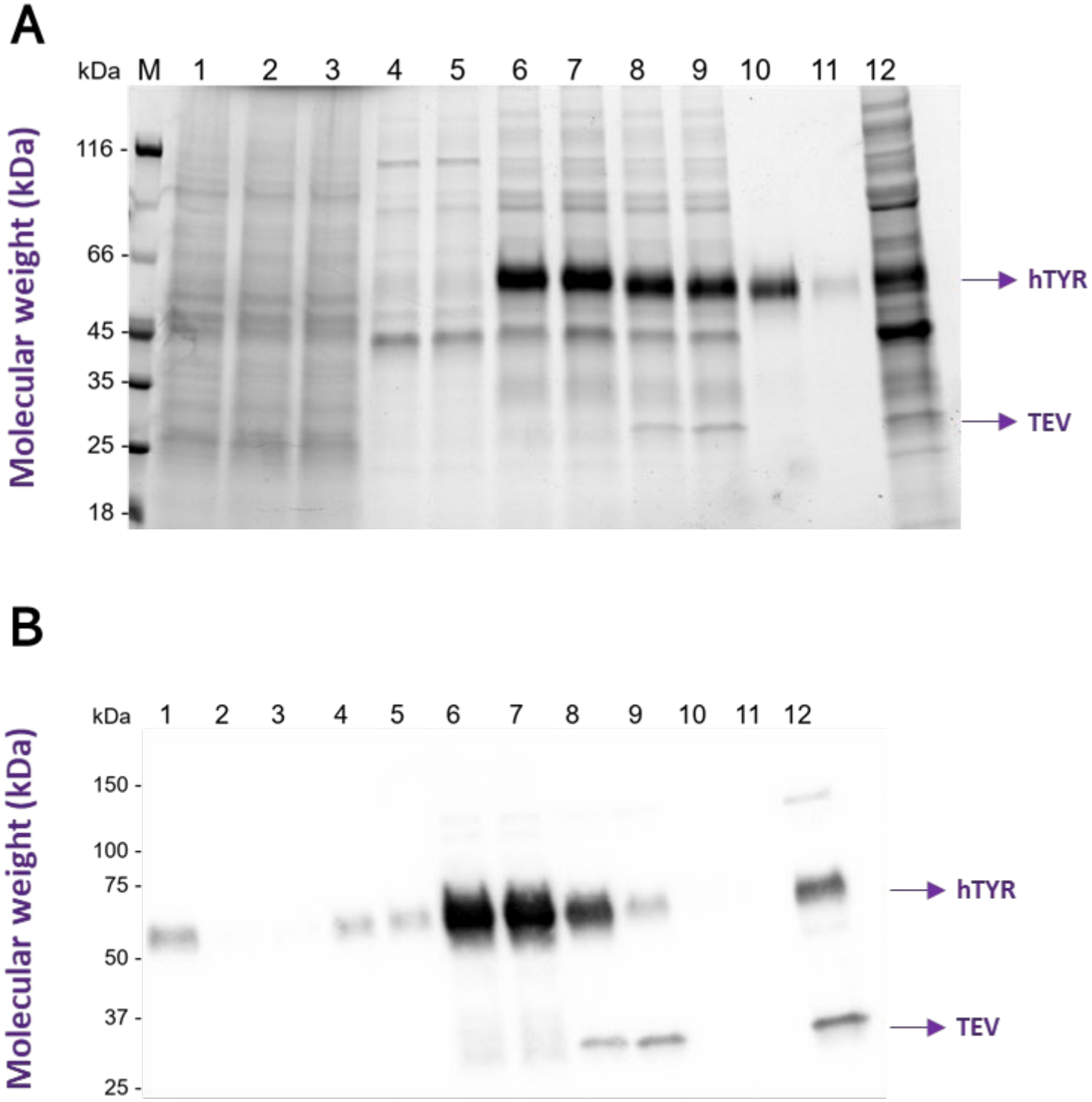
Protein purification analysis by (A) SDS-PAGE and (B) Western blot. Lane 1, insect cell supernatant; lanes 2 and 3, flow through Histrap Excel #1 and #2 run; lanes 4 and 5, HisTrap Excel run 1 & 2 column wash; lanes 6 and 7, HisTrap Excel run 1 & 2 elution; lane 8, sample after ON cleavage with TEV; lane 9, sample after another 3 hours of cleavage by adding a fresh aliquot of TEV protease; lane 10, flow through fraction of the 2nd reverse mode Histrap step; lane 11, a second sample of the flow through; lane 12, elution of the 2nd reverse mode Histrap.

### S4. hTYR purification protocol

Buffer preparation:

- Base buffer: 25 mM Tris, 150 mM NaCl, pH 7.8 (1L)
- Wash buffer: 25 mM Tris, 150 mM NaCl, 20 mM imidazole, pH 7.8
- Elution buffer: 25 mM Tris, 150 mM NaCl, 400 mM imidazole, pH 7.8
- Dialysis buffer: 25 mM Tris, 150 mM NaCl, pH 7.8 (2x 3L)
1. Upon receipt of supernatant (SN), 0.2 mM PMSF (protease inhibitor) was added, and SN was filtered through 0.22 µM filter.
2. A 5 mL HisTrap Excel column was equilibrated 5 mL with base buffer.
3. 2L SN was loaded on column and flow through (FT) was collected for analysis.
4. After loading, column was washed with wash buffer. This fraction was collected separately in case target protein already elutes at 20 mM imidazole.
5. Column-bound proteins were eluted with 20 mL elution buffer.
6. Approximately 300 µg of TEV protease were added to the eluate. The eluate was transferred to a dialysis membrane with a molecular weight cut off of 14 kDa. The eluate was dialysed against 3 L dialysis buffer overnight at 4°C while stirring.
7. Next morning, the dialysis tube was opened and another 300 µg of TEV were added. The dialysis membrane was transferred into fresh 3 L of dialysis buffer and dialysed for another 3 h at 4°C.

a. According to SDS-PAGE analysis, this step is necessary to improve the ratio of cleaved to non-cleaved protein.
b. Dialysis yielded a dilution factor of approximately 1:10,000, which decreased imidazole concentration to below 0.1 mM; this might be crucial to improve purity in the next step.
8. A 1 mL HisTrap HP column was equilibrated with base buffer.
9. The protein eluate was removed from the dialysis membrane and loaded on the HisTrap HP column. This time the FT containing the cleaved protein was collected. TEV protease (includes a Histag) the cleaved Histag of hTYR and impurities that bound to the column in the first purification step, were expected to bind to the column during this step.
10. Bound proteins were eluted from the column with 5-10 mL elution buffer. This fraction was kept for analysis.
11. SN and purification fractions were loaded onto a 4-20% gradient SDS-PAGE gel, imaged and transferred to a PVDF membrane for western blotting. hTYR-His was detected on the membranes using an anti-His-HRP antibody.
12. After confirmation of the target protein being present in the FT of the second purification step at sufficient purity, this fraction was concentrated to 2 mg/mL using a VivaSpin concentrator with a molecular weight cut off of 10 kDa.
13. Glycerol (as a freeze and aggregation protectant) at a final concentration of 10% was added to aliquots meant to be frozen.

**Figure S6.**
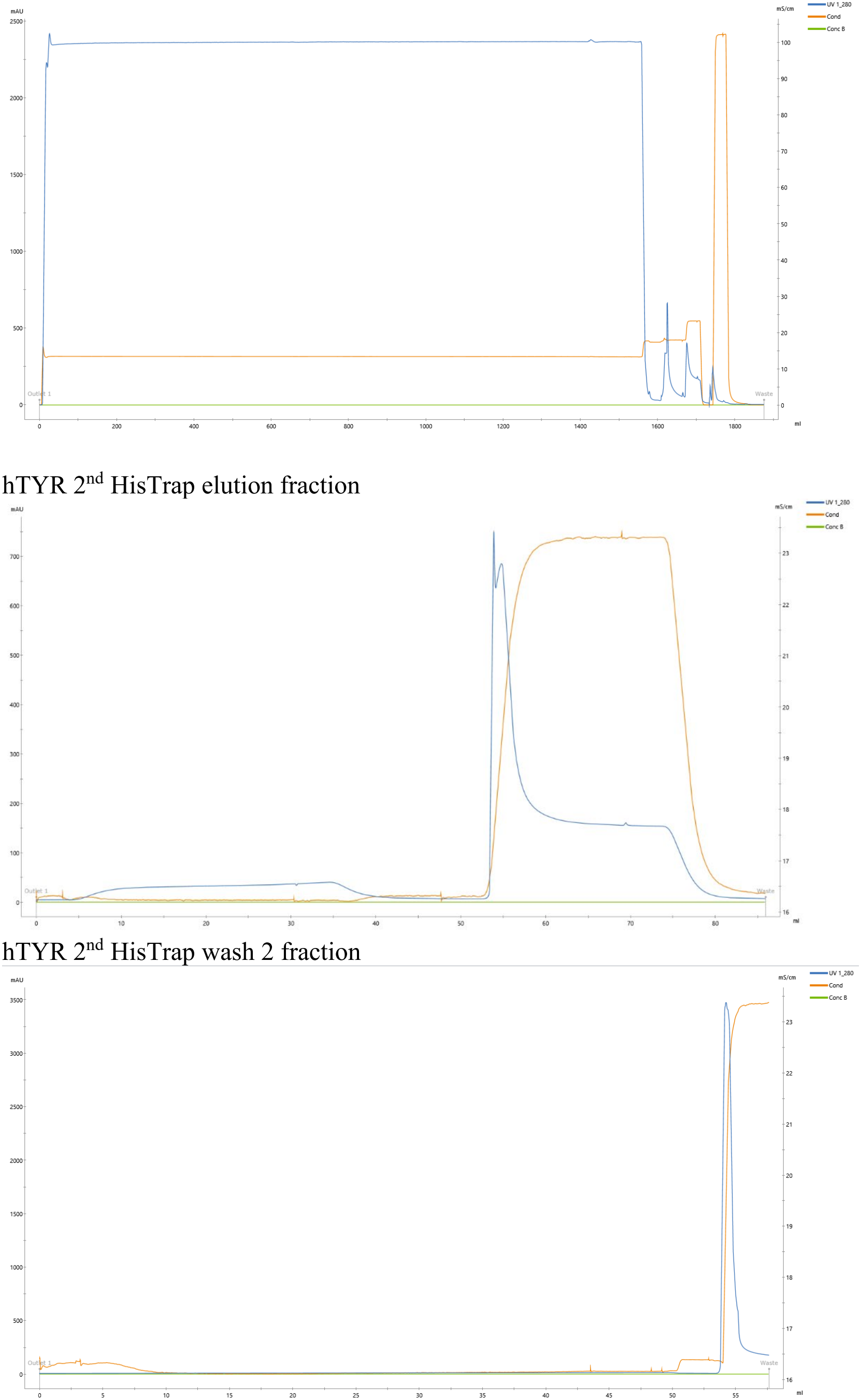
Purification by Immobilized metal affinity chromatography (iMAC)

**Figure S7.**
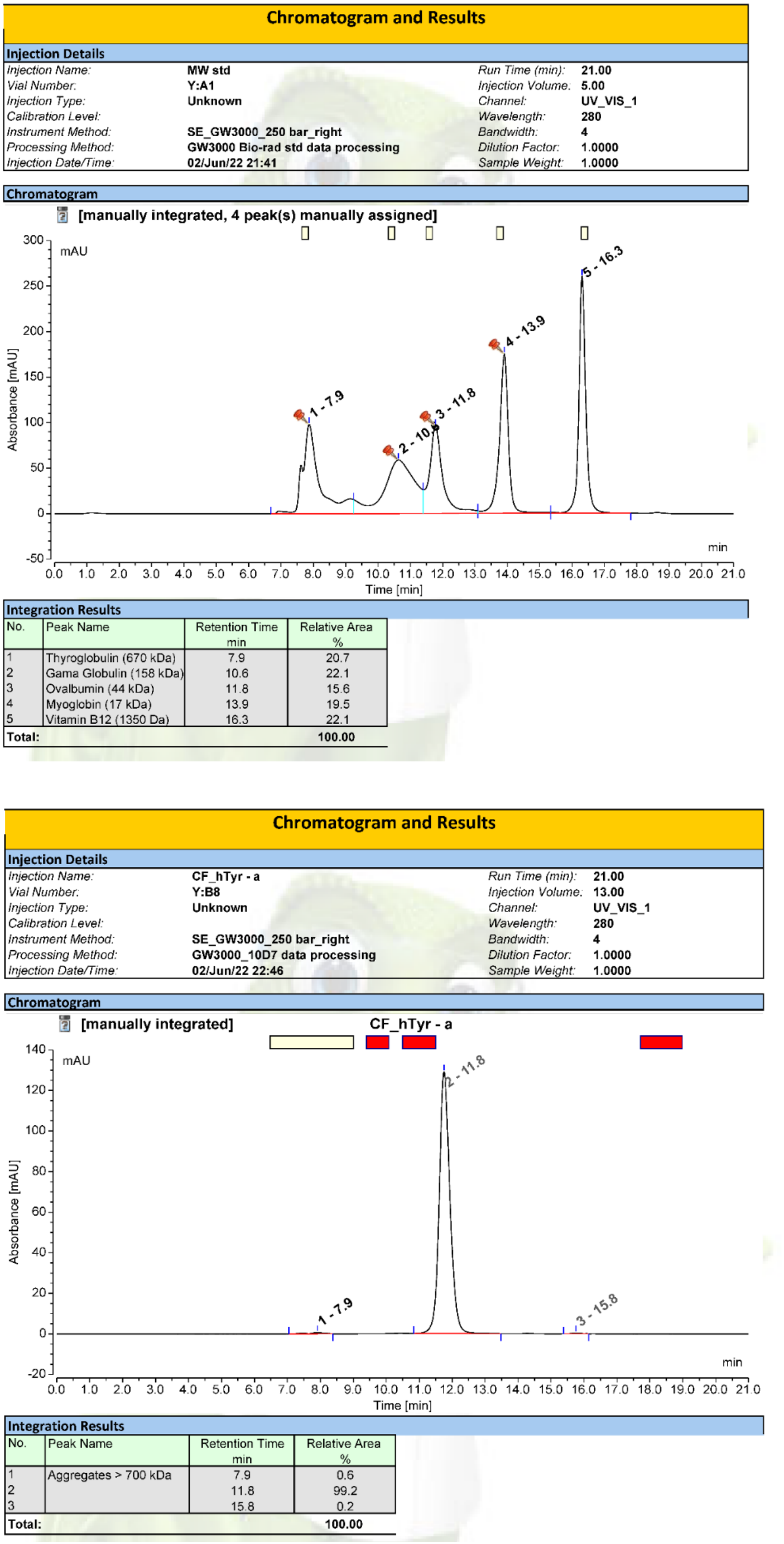
Protein size analysis of hTYR by HPLC-SEC

### S5. Effect of Freezing for storage

To investigate if freezing would influence the stability of purified protein and cause aggregation, the sizes of the cleaved and purified hTYR directly after the second purification and flash-frozen in liquid nitrogen were compared by using HPLC-SEC (**Figure S8**). No sign of aggregation was detected in the sample. The long shoulder towards a lower MW range may be due to residual impurities of undefined MWs. However, such impurities are not visible on the SDS-PAGE gel. When comparing the retention time of the samples to an MW calibration standard, hTYR elutes with an apparent MW of about 51 kDa, which is in good agreement with the theoretical MW of the cleaved protein (50.8 kDa). All cleaved and purified hTYR concentrated at 2 mg/mL were frozen with glycerol (as a freeze and aggregation protectant) at a final concentration of 10%. The final concentration of hTYR frozen in liquid nitrogen and stored under -80°C was 1.8 mg/mL.

**Figure S8.**
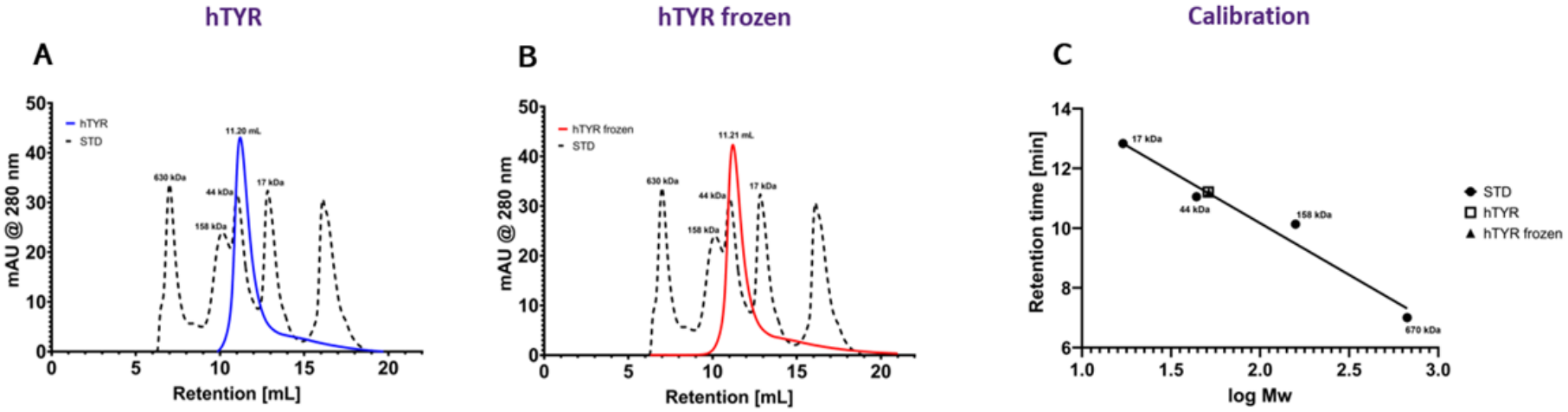
Protein size analysis of hTYR by HPLC-SEC. The retention times of the cleaved and purified hTYR directly after the second purification (A), which was further flash-frozen in liquid nitrogen and thawed after that (B), were compared to a MW standard. As indicated by almost identical retention times of both samples, human tyrosinase does not aggregate after one freeze and thaw cycle.

### S6. Bacterial Tyrosinase Expression

**Figure S9.**
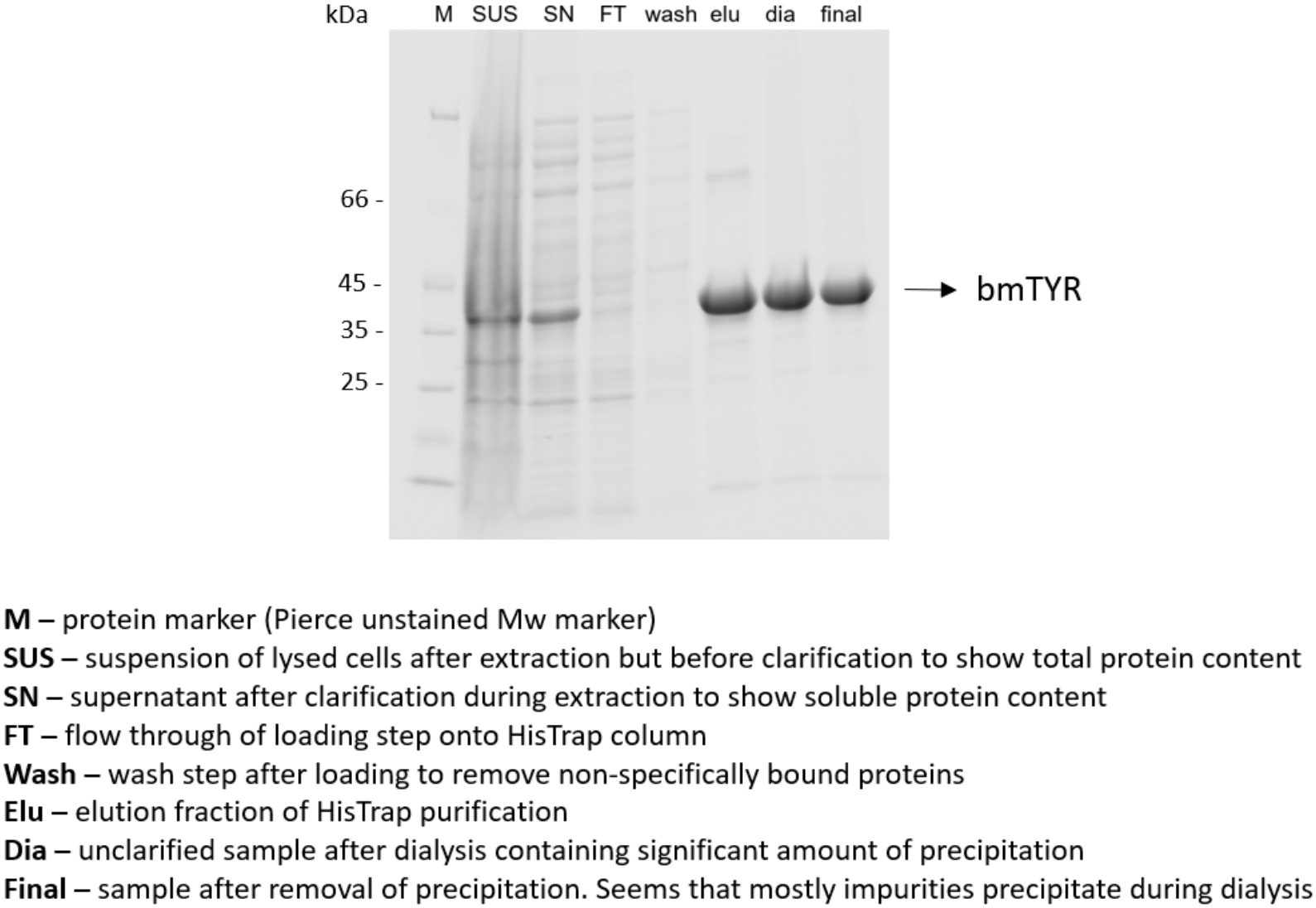
Protein purification analysis of bTYR by SDS-PAGE.

To investigate if freezing would influence the stability of purified bTYR protein and cause aggregation, the sizes of the cleaved and purified bTYR before and after freezing were compared using HPLC-SEC (**Figure S9**). No sign of aggregation was detected in the sample. The elongated shoulder towards the lower MW range is due to residual impurities. When comparing the retention time of the samples to an MW calibration standard, bTYR elutes with an MW of approximately 39 kDa, which is in good agreement with the theoretical MW of the protein.

**Figure S10.**
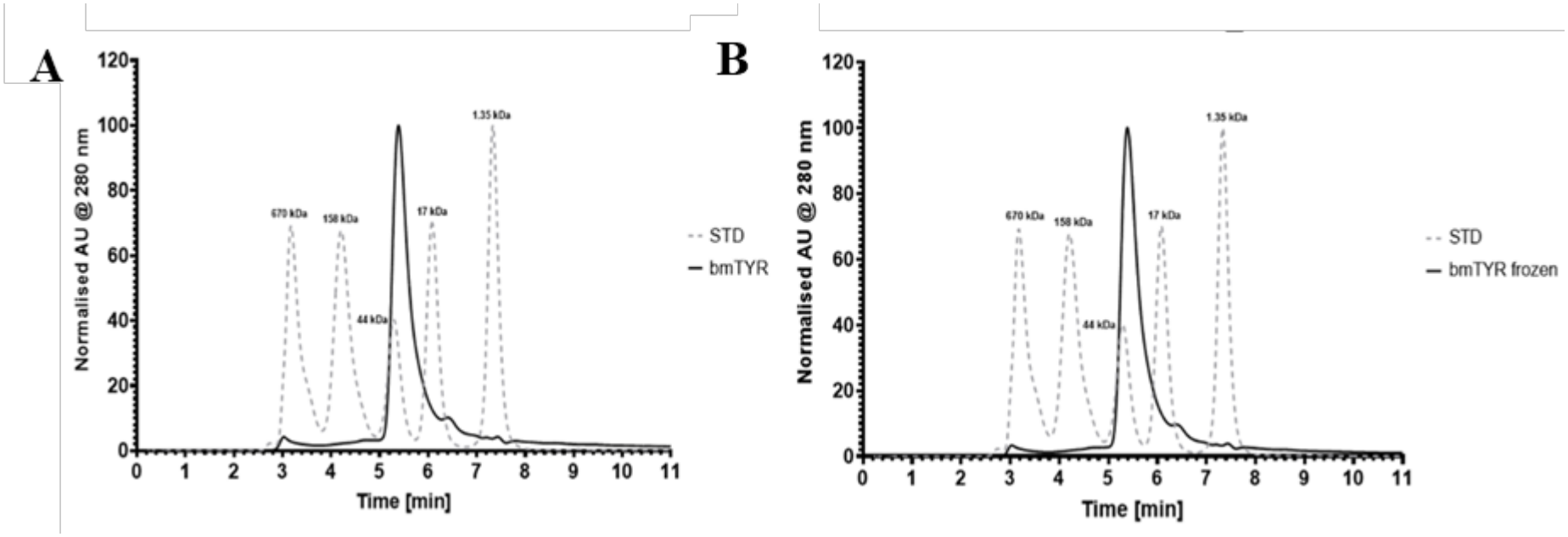
Protein size analysis of bTYR by HPLC-SEC before freezing (A) and after freezing (B). As indicated by almost identical retention times of both samples, bTYR does not aggregate after one freeze and thaw cycle.

### S7. Summary of mTYR inhibition assay results

| **Cpd. Name** | **Structure** | **mTYR inhibitory activity** IC<sub>50</sub>/ **% inhibition** |
|---|---|---|
| Kojic acid |  | 147 (134 to 161)<br>R<sup>2</sup> = 0.9981 |
| Rucinol |  | 0.4 (0.35 to 0.42)<br>R<sup>2</sup> = 0.9969 |
| 4-hexylresorcinol |  | 0.3 (0.30 to 0.35)<br>R<sup>2</sup> = 0.9981 |
| 4-Benzylresorcinol |  | 1.5 (1.4 to 1.6)<br>R<sup>2</sup> = 0.9982 |
| Thiamidol |  | 28 (19 to 44)<br>R<sup>2</sup> = 0.9569 |
| 4-propylresorcinol |  | 0.6 (0.51 to 0.61)<br>R<sup>2</sup> = 0.9965 |
| 4-Phenylethylresorcinol |  | 17 (15 to 18)<br>R<sup>2</sup> = 0.9964 |
| 4-Octylresorcinol |  | 0.4 (0.32 to 0.42)<br>R<sup>2</sup> = 0.9921 |
| Gallic acid |  | 42 (31 to 59)<br>R<sup>2</sup> = 0.9783 |
| Benzyl 2,4-dihydroxyphenyl ketone |  | 8 (4 to 14)<br>R<sup>2</sup> = 0.9470<br>20% @ 800 µM |
| Totarol |  | 10% @12.5 µM |
| Biochanin A |  | 5% @ 12.5 µM |
| Elamipretide |  | 20% @ 25 µM, but only 7% @ 800 µM |
| Luteolin |  | 22% @ 50 µM, but precipitation at 200~800 µM |
| 4-hydroxybenzaldehyde |  | 17% @ 400 µM |
| Kaempferol |  | No inhibition @ 800 µM |
| Apigenin |  | No inhibition @ 800 µM |
| Hydroquinone |  | No inhibition @ 800 µM |
| 2,4-dihydroxybenzophenone |  | No inhibition @ 800 µM |
| Methyl-2,4-dihydroxybenzoate |  | No inhibition @ 800 µM |
| Cannabidiol |  | No inhibition @ 800 µM |
| MitoQ |  | No inhibition @ 800 µM |
| 1-(4-(4-Bromobenzyloxy)-2-hydroxyphenyl)ethanone |  | No inhibition @ 800 µM) |
| 2,4-dihydroxybenzaldehyde |  | No inhibition @ 800 µM |
| 2',4'-Dihydroxyacetophenone |  | No inhibition @ 800 µM |
| β-Arbutin |  | Apparent substrate<br>K<sub>m</sub> = 39.83 (<444.5 µM) |
| Resveratrol |  | Apparent substrate<br>or activator |
| 5,7-dihydroxy-4-phenylcoumarin |  | Apparent substrate<br>or activator |
| 2’,4’-Dihydroxypropiophenone |  | Apparent substrate<br>or activator |
| Genistein |  | Apparent substrate<br>or activator |

## References

1. Olivares, C.; Solano, F., New insights into the active site structure and catalytic mechanism of tyrosinase and its related proteins. Pigment Cell Melanoma Res 2009, 22 (6), 750–760 DOI: 10.1111/j.1755-148X.2009.00636.x.

2. Ramsden, C. A.; Riley, P. A., Tyrosinase: the four oxidation states of the active site and their relevance to enzymatic activation, oxidation and inactivation. Bioorg Med Chem 2014, 22 (8), 2388–2395 DOI: 10.1016/j.bmc.2014.02.048.

3. Sánchez-Ferrer, A.; Rodríguez-López, J. N.; García-Cánovas, F.; García-Carmona, F., Tyrosinase: a comprehensive review of its mechanism. Biochim Biophys Acta 1995, 1247 (1), 1–11 DOI: 10.1016/0167-4838(94)00204-t.

4. Loizzo, M. R.; Tundis, R.; Menichini, F., Natural and Synthetic Tyrosinase Inhibitors as Antibrowning Agents: An Update. Comprehensive Reviews in Food Science and Food Safety 2012, 11 (4), 378–398 DOI: 10.1111/j.1541-4337.2012.00191.x.

5. Suzukawa, A. A.; Vieira, A.; Winnischofer, S. M. B.; Scalfo, A. C.; Di Mascio, P.; Ferreira, A. M. d. C.; Ravanat, J.-L.; Martins, D. d. L.; Rocha, M. E. M.; Martinez, G. R., Novel properties of melanins include promotion of DNA strand breaks, impairment of repair, and reduced ability to damage DNA after quenching of singlet oxygen. Free Radical Biology and Medicine 2012, 52 (9), 1945–1953 DOI: 10.1016/j.freeradbiomed.2012.02.039.

6. Iozumi, K.; Hoganson, G. E.; Pennella, R.; Everett, M. A.; Fuller, B. B., Role of tyrosinase as the determinant of pigmentation in cultured human melanocytes. J Invest Dermatol 1993, 100 (6), 806–811 DOI: 10.1111/1523-1747.ep12476630.

7. Del Bino, S.; Duval, C.; Bernerd, F., Clinical and Biological Characterization of Skin Pigmentation Diversity and Its Consequences on UV Impact. Int J Mol Sci 2018, 19 (9), DOI: 10.3390/ijms19092668.

8. Yamaguchi, Y.; Hearing, V. J., Melanocytes and their diseases. Cold Spring Harb Perspect Med 2014, 4 (5), DOI: 10.1101/cshperspect.a017046.

9. Lotten, M. A. V.; Bourne, A. K.; Amechi, C.; Mayo, T. T., Hydroquinone and Emerging Depigmenting Agents: Clinical Guidelines, Regulatory History, and Global Safety Considerations. Journal of Drugs in Dermatology 2026, 25 (4), 363 DOI.

10. Rendon, M. I.; Gaviria, J. I., Review of Skin-Lightening Agents. Dermatologic Surgery 2005, 31 (s1), 886–890 DOI: 10.1111/j.1524-4725.2005.31736.

11. Liyanage, A.; Liyanage, G.; Sirimanna, G.; Schürer, N., Comparative Study on Depigmenting Agents in Skin of Color. J Clin Aesthet Dermatol 2022, 15 (2), 12–17 DOI.

12. Aris, M.; Zubieta, M. R.; Colombo, M.; Arriaga, J. M.; Bianchini, M.; Alperovich, M.; Bravo, A. I.; Barrio, M. M.; Mordoh, J., MART-1- and gp100-Expressing and -Non-Expressing Melanoma Cells Are Equally Proliferative in Tumors and Clonogenic In Vitro. Journal of Investigative Dermatology 2012, 132 (2), 365–374 DOI: 10.1038/jid.2011.312.

13. Yuan, J.; Ginsberg, B.; Page, D.; Li, Y.; Rasalan, T.; Gallardo, H. F.; Xu, Y.; Adams, S.; Bhardwaj, N.; Busam, K.; Old, L. J.; Allison, J. P.; Jungbluth, A.; Wolchok, J. D., CTLA-4 blockade increases antigen-specific CD8+ T cells in prevaccinated patients with melanoma: three cases. Cancer Immunology, Immunotherapy 2011, 60 (8), 1137–1146 DOI: 10.1007/s00262-011-1011-9.

14. Li, Y.; Yang, K.; Zhao, L., Tyrosinase inhibitors as melanoma sensitizers: Boosting therapeutic efficacy. Supramolecular Materials 2025, 4, 100109 DOI: 10.1016/j.supmat.2025.100109.

15. Jin, W.; Stehbens, S. J.; Barnard, R. T.; Blaskovich, M. A. T.; Ziora, Z. M., Dysregulation of tyrosinase activity: a potential link between skin disorders and neurodegeneration. Journal of Pharmacy and Pharmacology 2024, 76 (1), 13–22 DOI: 10.1093/jpp/rgad107.

16. hTYR price, Cat .No. TYR-220H www.creativebiomart.net/recombinant-human-tyrosinase-gst-tagged-384647.htm; mTYR price from Sigma-Aldrich, Cat No. T3824-25KU www.sigmaaldrich.com/AU/en/product/sigma/t3824 based on 25,000 units and Specific activity ≥1000 unit/mg solid; as of Dec 4 2026.

17. Ismaya, W. T.; Rozeboom, H. J.; Weijn, A.; Mes, J. J.; Fusetti, F.; Wichers, H. J.; Dijkstra, B. W., Crystal structure of Agaricus bisporus mushroom tyrosinase: identity of the tetramer subunits and interaction with tropolone. Biochemistry 2011, 50 (24), 5477–5486 DOI: 10.1021/bi200395t.

18. Deri, B.; Kanteev, M.; Goldfeder, M.; Lecina, D.; Guallar, V.; Adir, N.; Fishman, A., The unravelling of the complex pattern of tyrosinase inhibition. Sci Rep 2016, 6, 34993 DOI: 10.1038/srep34993.

19. Ferro, S.; Deri, B.; Germanò, M. P.; Gitto, R.; Ielo, L.; Buemi, M. R.; Certo, G.; Vittorio, S.; Rapisarda, A.; Pazy, Y.; Fishman, A.; De Luca, L., Targeting Tyrosinase: Development and Structural Insights of Novel Inhibitors Bearing Arylpiperidine and Arylpiperazine Fragments. Journal of Medicinal Chemistry 2018, 61 (9), 3908–3917 DOI: 10.1021/acs.jmedchem.7b01745.

20. Kong, K. H.; Park, S. Y.; Hong, M. P.; Cho, S. H., Expression and characterization of human tyrosinase from a bacterial expression system. Comp Biochem Physiol B Biochem Mol Biol 2000, 125 (4), 563–569 DOI: 10.1016/s0305-0491(00)00163-2.

21. Ji-Na, K.; Hee-Jin, L.; Dong-Hyun, J.; Kwang-Hoon, K., Characterization of Human Tyrosinase Ectodomain Expressed in Escherichia coli. Protein & Peptide Letters 2010, 17 (8), 1026–1030 DOI: 10.2174/092986610791498957.

22. Fogal, S.; Carotti, M.; Giaretta, L.; Lanciai, F.; Nogara, L.; Bubacco, L.; Bergantino, E., Human tyrosinase produced in insect cells: a landmark for the screening of new drugs addressing its activity. Mol Biotechnol 2015, 57 (1), 45–57 DOI: 10.1007/s12033-014-9800-y.

23. Lai, X.; Soler-Lopez, M.; Wichers, H. J.; Dijkstra, B. W., Large-Scale Recombinant Expression and Purification of Human Tyrosinase Suitable for Structural Studies. PLoS One 2016, 11 (8), e0161697 DOI: 10.1371/journal.pone.0161697.

24. Dolinska, M. B.; Kovaleva, E.; Backlund, P.; Wingfield, P. T.; Brooks, B. P.; Sergeev, Y. V., Albinism-causing mutations in recombinant human tyrosinase alter intrinsic enzymatic activity. PLoS One 2014, 9 (1), e84494 DOI: 10.1371/journal.pone.0084494.

25. Kus, N. J.; Dolinska, M. B.; Young, K. L., 2nd; Dimitriadis, E. K.; Wingfield, P. T.; Sergeev, Y. V., Membrane-associated human tyrosinase is an enzymatically active monomeric glycoprotein. PLoS One 2018, 13 (6), e0198247 DOI: 10.1371/journal.pone.0198247.

26. Cordes, P.; Sun, W.; Wolber, R.; Kolbe, L.; Klebe, G.; Röhm, K.-H., Expression in non-melanogenic systems and purification of soluble variants of human tyrosinase. Biological Chemistry 2013, 394 (5), 685–693 DOI: 10.1515/hsz-2012-0300.

27. Roulier, B.; Rush, I.; Lazinski, L. M.; Pérès, B.; Olleik, H.; Royal, G.; Fishman, A.; Maresca, M.; Haudecoeur, R., Resorcinol-based hemiindigoid derivatives as human tyrosinase inhibitors and melanogenesis suppressors in human melanoma cells. Eur J Med Chem 2023, 246, 114972 DOI: 10.1016/j.ejmech.2022.114972.

